# Restoration of NRG-ERBB signalling rescues cardiac functional deficits in paediatric dilated cardiomyopathy

**DOI:** 10.64898/2026.12.21.775638

**Authors:** Marcos Sande-Melón, Valerii Iaprintsev, Neda R Mehdiabadi, Hayley L. Pointer, Hannah Huckstep, Lina H. H. Le, Yulia Mitina, Pooja Venkat, Adam T. Piers, Ingrid King, Jacob Mathew, Igor E. Konstantinov, Robert G. Weintraub, Carlos C. Smith-Diaz, Alexandra Butters, Fernando J. Rossello, Mirana Ramialison, Jodie Ingles, Christina V. Theodoris, Alejandro Hidalgo, Benjamin Quick, Walter G. Thomas, Melissa E. Reichelt, Kevin I. Watt, Sean J. Humphrey, David A. Elliott, Enzo R. Porrello

**Affiliations:** Murdoch Children’s Research Institute, The Royal Children’s Hospital, Melbourne, VIC, Australia; Novo Nordisk Foundation Centre for Stem Cell Medicine (reNEW), Murdoch Children’s Research Institute, Melbourne, Australia; Department of Paediatrics, University of Melbourne, Australia; Department of Cardiac Surgery, Royal Children’s Hospital, Melbourne, Victoria, Australia; Melbourne Centre for Cardiovascular Genomics and Regenerative Medicine, Melbourne, VIC, Australia; Department of Cardiology, Royal Children’s Hospital, Melbourne, VIC, Australia; Garvan Institute of Medical Research and University of New South Wales, Sydney, NSW, Australia; School of Clinical Medicine, Faculty of Medicine and Health, University of New South Wales, Sydney, NSW, Australia; Department of Clinical Pathology, University of Melbourne, Melbourne, VIC, Australia; Australian Regenerative Medicine Institute, Monash University, Melbourne, Australia; Department of Cardiology, Royal Prince Alfred Hospital, Sydney, NSW, Australia; Gladstone Institute of Cardiovascular Disease, San Francisco, CA, USA; Gladstone Institute of Data Science and Biotechnology, San Francisco, CA, USA; Department of Pediatrics, Institute for Human Genetics, Cardiovascular Research Institute, University of California, San Francisco, San Francisco, CA, USA; School of Biomedical Sciences, The University of Queensland, Australia; Centre for Cardiovascular Health and Research, The University of Queensland, QLD, Australia; Department of Anatomy and Physiology, University of Melbourne, Melbourne, Victoria, Australia

## Abstract

Paediatric dilated cardiomyopathy (pDCM) is the leading cause of heart failure in children. pDCM has few treatment options available, and its broad genetic diversity hampers therapeutic development. We hypothesized that despite this genetic heterogeneity, pDCM may converge on shared signalling networks amenable to targeted intervention. Here, we develop an integrated phosphoproteomic platform combining human heart tissue and patient-derived iPSC models, spanning diverse genetic aetiologies, to define perturbed signalling cascades in pDCM. We quantified 51,403 unique phosphosites across 133 phosphoproteomes, with 8,890 differentially phosphorylated sites captured among human myocardium, 2D iPSC-derived cardiac monolayers and 3D iPSC-derived cardiac organoids. These data sets uncover highly complex and temporally resolved signalling programmes during the development of pDCM *in vitro* and *in vivo*. Integrated kinase activity inference and pathway analysis revealed suppression of ERBB–PI3K–AKT and cyclic-nucleotide (PKA/PKG) kinase signalling as a convergent feature of pDCM. Treatment with Neuregulin-1β (NRG1β) improved cardiac contractility across four independent iPSC genetic models of pDCM harbouring disease-causing variants in *TTN, TPM1, TNNT2* and *DSP*. NRG1β treatment reactivated ERBB signalling and cell cycle activity, restoring contractile force toward isogenic control levels in an ERBB2-dependent manner. Thus, this work delineates signalling alterations underlying pDCM and identifies the NRG1–ERBB–PI3K–AKT signalling axis as a tractable therapeutic target in pDCM of diverse genetic origins.

---

Paediatric dilated cardiomyopathy (pDCM) is the most common indication for cardiac transplantation in children^1^, with expected survival less than two years without transplantation or mechanical circulatory support^2,3^. Frontline pharmacotherapy offers only symptomatic relief using drugs repurposed from heart failure management in adults (e.g. β-blockers, angiotensin-converting enzyme inhibitors, angiotensin receptor–neprilysin inhibitors and mineralocorticoid receptor antagonists), which do not target the primary molecular drivers of pDCM^2,4^. This pharmaceutical gap is compounded by genetic heterogeneity in pDCM. Pathogenic variants in more than 50 genes have been linked to pDCM, spanning sarcomeric, cytoskeletal/desmosomal and other structural gene classes, alongside inflammatory (myocarditis-associated) and idiopathic disease^5,6^. DCM in children spans a wider spectrum of aetiologies and developmental contexts than adult-onset disease^7^. Whether this reflects a shared, druggable molecular state remains unresolved. Protein phosphorylation is the principal regulatory layer linking genetic and environmental insults to the contractile, metabolic and survival programmes disrupted in disease^8–12^. Kinase cascades, including PKA, PKC, CaMKII, MAPK and PI3K–AKT, govern sarcomere function, excitation–contraction coupling and cardiomyocyte survival. Proteomic and phosphoproteomic profiling have begun to characterise the signalling landscape in adult DCM, identifying candidate kinases and disease-associated phosphoproteomic signatures^11,13^, with individual kinases showing therapeutic promise in preclinical heart failure models^14,15^. However, the cardiac kinome has never been systematically mapped in children with DCM. Moreover, whether adult-derived signatures generalise to the genetically and developmentally distinct paediatric setting is unclear^11,13^.

Here we provide a rich phosphoproteomic resource of human myocardium and patient-derived induced pluripotent stem cell (iPSC)-cardiac models to interrogate convergent and genotype-specific signalling in pDCM. Leveraging advances in high-sensitivity mass spectrometry^16,17^, we performed deep phosphoproteomics and proteomics on left ventricular biopsies (n=42) and four iPSC-derived pDCM models (variants in *DSP, TNNT2, TPM1, TTN*) across differentiation time-points (n=91), totalling 133 phosphoproteomes with 51,403 unique phosphosites. Integrated kinase activity inference and pathway analysis identified suppression of ERBB–PI3K–AKT and cyclic-nucleotide (PKA/PKG) kinase signalling as a convergent feature of pDCM. Restoring this axis by treatment with NRG1β reactivated ERBB signalling and rescued cardiac contractile defects across four genetic models of pDCM.

## Results

### Phosphoproteomics reveals coordinated suppression of ERBB and cyclic-nucleotide kinase signalling in human paediatric pDCM

To define the phosphoproteomic signature of human pDCM, we performed quantitative phosphoproteomics on left ventricular apical biopsies from 28 pDCM patients taken at the time of ventricular assist device (VAD) implantation and 14 non-diseased donor hearts (Fig. 1a, b). The cohort spanned infancy to late adolescence (mean age of 5.0 years) with sex representation (37% female; 63% male) and diverse disease causation: 15% sarcomeric pathogenic variants, 26% non-sarcomeric variants, 19% myocarditis-associated and 41% idiopathic (Fig. 1a; Table 1). Phosphoproteomics detected 44,794 phosphosites (Supplementary Fig. 1), of which 1,267 were significantly downregulated in pDCM and 981 upregulated in pDCM (adj. *P* < 0.05; |log_2_FC| > 1) (Fig. 1c). Clustering clearly separated donor from pDCM samples, establishing the phosphoproteome as a robust fingerprint of pDCM (Fig. 1d). pDCM phosphoproteomes were highly concordant across all four disease aetiologies analysed (Extended Data Fig. 1), corresponding to 772 and 607 differentially enriched phosphoproteins in donor and pDCM samples, respectively (Fig. 1c, e). No significant sex-differences were detected (Data not shown). Donor-enriched phosphosites mapped to cytoskeletal/trafficking proteins (e.g. TUBA1B, MYOF), whereas pDCM-enriched sites mapped to structural proteins (e.g. MYH6, ACTN2, DMD) (Fig. 1c).

**Table 1.** Characteristics of the paediatric cohort. Left ventricular myocardium from 28 children with dilated cardiomyopathy (DCM), sampled at ventricular assist device (VAD) implantation, and 14 non-failing donor hearts. Aetiology: idiopathic (no causal variant identified), genetic (gene carrying the variant shown) or myocarditis associated. Category gives the group used in the aetiology comparisons; the two hearts with Barth syndrome were not assigned to a group (–). Age is age at VAD implantation (DCM) or at donation (donors); sex as recorded. LVEDD, left ventricular end-diastolic diameter at VAD implantation (median 4.8 cm, range 2.8–6.9). ECMO, extracorporeal membrane oxygenation before VAD implantation (10 of 22). Outcome at last follow-up: 15 transplanted, 5 died, 2 recovered. LVEDD, ECMO and outcome were not available for the five hearts with myocarditis-associated disease. *Excluded from the analyses as an outlier. F, female; M, male. **Based on a clinical diagnosis of Barth syndrome. *** VUS: Variant of uncertain significance.

| **Code** | **Aetiology** | **Sex** | **Age (years)** | **Category** | **LVEDD at VAD (cm)** | **ECMO before VAD** | **Outcome** |
|---|---|---|---|---|---|---|---|
| DCM 1 | *PPP1R13L* | F | 2.8 | Non-sarcomeric | 3.9 | Yes | Died |
| DCM 2 | Idiopathic | F | 0.5 | Idiopathic | 3.1 | Yes | Recovered |
| DCM 3** | Barth Syndrome | M | 0.6 |  | 3.7 | Yes | Died |
| DCM 4* | Idiopathic | M | 8.7 | Idiopathic | 4.6 | No | Transplanted |
| DCM 5 | Idiopathic | M | 0.4 | Idiopathic | 4.8 | No | Transplanted |
| DCM 6 | Idiopathic | M | 10.8 | Idiopathic | 6.6 | No | Transplanted |
| DCM 7 | Idiopathic | F | 2.7 | Idiopathic | 4.4 | Yes | Transplanted |
| DCM 8 | Idiopathic | F | 10.2 | Idiopathic | 6.3 | Yes | Transplanted |
| DCM 9 | Idiopathic | F | 12.9 | Idiopathic | 6.4 | No | Transplanted |
| DCM 10 | Idiopathic | M | 5.9 | Idiopathic | 6.2 | Yes | Died |
| DCM 11 | *DSP* | F | 10.9 | Non-sarcomeric | 6.9 | No | Transplanted |
| DCM 12 | *NEXN* | F | 8.6 | Non-sarcomeric | 5.6 | No | Died |
| DCM 13 | *DSP* | M | 5.3 | Non-sarcomeric | 5.8 | Yes | Transplanted |
| DCM 14 | Idiopathic | M | 0.3 | Idiopathic | 4.4 | No | Died |
| DCM 15 | *Barth Syndrome (TAFAZZIN)* | M | 1.8 | - | 2.8 | Yes | Transplanted |
| DCM 16 | *PPP1R13L* | M | 3.1 | Idiopathic | 4.6 | No | Transplanted |
| DCM 17 | Idiopathic | F | 13.1 | Idiopathic | 6.3 | No | Transplanted |
| DCM 18 | *TTN* | M | 1.3 | Sarcomeric | 5.0 | Yes | Transplanted |
| DCM 19 | Idiopathic | M | 3.6 | Idiopathic | 4.6 | No | Recovered |
| DCM 20 | *TPM1* | M | 0.2 | Sarcomeric | 4.4 | No | Transplanted |
| DCM 21 | *ACTC1* | F | 9.6 | Sarcomeric | 6.7 | Yes | Transplanted |
| DCM 22 | *TNNI3\*\*\** | M | 0.9 | Sarcomeric | 4.8 | No | Transplanted |
| DCM 23 | Myocarditis | M | 1.5 | Myocarditis |  |  |  |
| DCM 24 | Myocarditis | M | 1.3 | Myocarditis |  |  |  |
| DCM 25 | Myocarditis | F | 1.0 | Myocarditis |  |  |  |
| DCM 26 | Myocarditis | M | 14.7 | Myocarditis |  |  |  |
| DCM 27 | Myocarditis | M | 1.9 | Myocarditis |  |  |  |
| Donor 1 | Donor | F | 4 | Donor |  |  |  |
| Donor 2 | Donor | M | 4 | Donor |  |  |  |
| Donor 3 | Donor | M | 3 | Donor |  |  |  |
| Donor 4 | Donor | F | 3 | Donor |  |  |  |
| Donor 5 | Donor | M | 3 | Donor |  |  |  |
| Donor 6 | Donor | F | 3 | Donor |  |  |  |
| Donor 7 | Donor | F | 4 | Donor |  |  |  |
| Donor 8 | Donor | M | 14 | Donor |  |  |  |
| Donor 9 | Donor | M | 32 | Donor |  |  |  |
| Donor 10 | Donor | M | 16 | Donor |  |  |  |
| Donor 11 | Donor | M | 25 | Donor |  |  |  |
| Donor 12 | Donor | F | 23 | Donor |  |  |  |
| Donor 13 | Donor | F | 27 | Donor |  |  |  |
| Donor 14 | Donor | F | 37 | Donor |  |  |  |

**Fig. 1.**
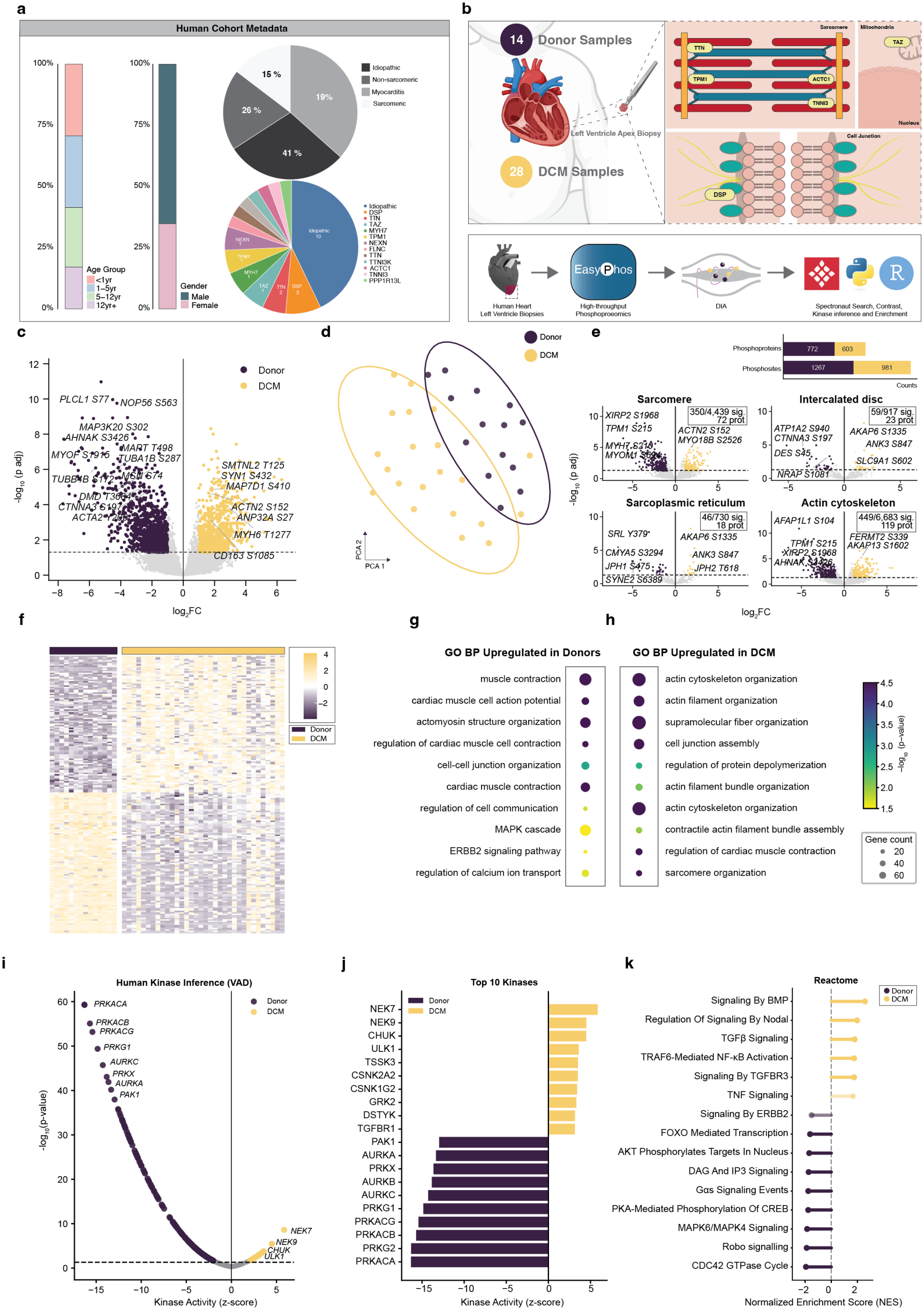
Human pDCM phosphoproteomics reveals coordinated suppression of ERBB and cyclic-nucleotide kinase signalling. **a**, Clinical metadata for the pDCM cohort. Stacked bars show age-group and sex distribution; pie charts show aetiological classification (top) and the distribution of pathogenic gene variants (bottom). **b**, Experimental workflow. Left ventricular apex biopsies from 28 pDCM patients and 14 non-diseased donor hearts were processed by EasyPhos phosphopeptide enrichment and analysed by data-independent acquisition mass spectrometry on an Orbitrap Astral, followed by Spectronaut search, contrast analysis and kinase inference. Representative graphical illustration of sarcomeric, mitochondrial and cell-junction proteins affected by cohort disease genes. **c**, Volcano plot of all phosphosites (pDCM vs donor). Gold, enriched in pDCM (adj. *P* < 0.05, log_2_FC > 1); dark purple, enriched in donor (adj. *P* < 0.05, log_2_FC < −1); grey, non-significant. **d**, PCA of all samples on the full phosphoproteomic level (gold, pDCM; purple, donor). **e**, Top, total phosphoprotein and phosphosite counts enriched in donor (purple) or pDCM (gold). Bottom, GO cellular-component volcano plots for the sarcomere, intercalated disc, sarcoplasmic reticulum and actin cytoskeleton; significant-site and contributing-phosphosite counts are annotated. **f**, Hierarchical clustering heatmap of differentially regulated phosphosites (adj. *P* < 0.05, |log_2_FC| > 1); columns are patients (gold, pDCM; purple, donor); colour encodes z-scored intensity. **g**,**h**, GO Biological Process dot plots for donor-enriched (**g**) and pDCM-enriched (**h**) phosphoproteomes; dot size encodes gene count, colour encodes −log_10_(*p*-value). **i**, Kinase activity inference for the cohort (all pDCM vs all donor); x-axis, kinase activity z-score (phosphonetworks); y-axis, −log_10_(*p*-value); purple, donor-active; gold, pDCM-active; dashed line, significance threshold. **j**, Top 20 kinases ranked by absolute activity z-score, coloured by direction. **k**, Reactome pathway enrichment lollipop plot; x-axis, normalised enrichment score (NES); purple, enriched in donor; gold, enriched in pDCM.

Differentially regulated phosphosites concentrated in cardiomyocyte structural and contractile compartments. Gene Ontology (GO) cellular component (CC) analysis identified differentially expressed phosphosites related to the sarcomere (350 significant sites across 72 phosphoproteins), the intercalated-disc (59 sites across 23 phosphoproteins), sarcoplasmic reticulum (46 sites across 18 phosphoproteins) and actin-cytoskeleton (449 sites across 119 phosphoproteins) (Fig. 1e). Most differentially regulated phosphosites were functionally uncharacterised: of 2,187 unique regulated sites, 151 (6.9%) had a known function, 18 of which were identified by our own literature curation, and 278 (12.7%) had not been reported previously. Known regulatory sites were more frequent among sites with reduced phosphorylation in pDCM compared to sites with increased phosphorylation in pDCM (104 of 1,235, 8.4%, versus 47 of 952, 4.9%). Kinase inference was restricted to sites with a high predicted functional score (Extended Data Fig. 2). Hierarchical clustering of the differentially regulated phosphosites clearly segregated pDCM from donor samples (Fig. 1f). GO biological process (BP) analysis of pDCM downregulated phosphosites recovered core cardiomyocyte functions including action-potential regulation, actomyosin organisation, cell–cell junction organisation, the MAPK cascade and ERBB2 signalling (Fig. 1g). In contrast, pDCM-enriched phosphoproteins were enriched for actin/microtubule cytoskeletal remodelling and regulation of protein depolymerisation (Fig. 1h). Substrate-based kinase inference^19,20^ showed donor hearts had strongly elevated activity of cyclic-nucleotide-regulated kinases (PRKACA/B/G, PRKG1/2) and Aurora kinases, together with PAK1, whereas pDCM hearts showed elevated NEK-family, ULK1, CHUK and casein-kinase activity (Fig. 1i, j). This signature was reproducible when each aetiology was analysed independently (Extended Data Figs. 2 and 3). Reactome pathway enrichment analysis converged on suppression of ERBB2, AKT-mediated nuclear phosphorylation, Gαs and PKA/CREB signalling in pDCM, with elevated BMP, TGFβ and TNF signalling (Fig. 1k).

To test whether this kinase signature extends to adult disease, we processed three public adult heart-failure phosphoproteomes using our pipeline^11,18–20^ (Extended Data Fig. 4a–d). All three shifted the ERBB–PI3K–AKT–mTOR, AKT–S6K–SGK and PKA/PKG axes in the same direction as pDCM (z-score; −3.5 to −5.7 in adults and −4.1 to −7.7 in pDCM; Extended Data Fig. 4b and c). However, ERBB signalling was only significantly suppressed in pDCM (z-score; −3.8, against −1.1 to −1.4 in adults; Extended Data Fig. 4b). In addition, stress-activated and proline-directed kinases (JNK, p38, ERK, CDK8/19; Extended Data Fig. 4c) were upregulated in adult DCM but not in pDCM. In paired adult samples taken before and after LVAD support^20^, PI3K pathway activity at the transcriptional level was lower in failing than non-failing hearts, increased after mechanical unloading and was higher in patients who later recovered following mechanical unloading (Extended Data Fig. 4d). Together, these data show that suppression of ERBB, PKA/PKG and Aurora kinase signalling, alongside increased pro-fibrotic signalling, are a feature of pDCM across aetiologies.

### pDCM proteomes mirror phosphoproteomic signatures

To complement the phosphoproteomic findings, we performed total proteome profiling of the same samples (Fig. 2a). Of 10,856 quantified proteins (Supplementary Fig. 2), 549 were differentially expressed (adj. P < 0.05; |log_2_FC| > 1) in pDCM vs donors: 239 downregulated and 310 upregulated in pDCM (Fig. 2b, d). We predicted the cell-type composition of each proteome from paediatric heart snRNA-seq, cardiomyocyte proteins dominated every biopsy (median 69% of cell-type-specific signal in donor, 65% in pDCM), with a shift towards fibroblast and immune proteins in pDCM (Fig. 2f, g). No significant sex differences were found. The pDCM proteome was dominated by extracellular-matrix and remodelling factors (e.g. ARRB2, HDAC5, MAPK1), whereas donor hearts retained higher mitochondrial and contractile protein expression (e.g. MYH6, ATP2A2, RYR2, DSP) (Fig. 2b), with PCA showing clear separation by condition (Fig. 2c). The subcellular compartmentalisation of differentially expressed proteins mirrored the phosphoproteome, with protein mass shifting from sarcomeric to extracellular matrix and cytoskeletal compartments in pDCM (Fig. 2e, h), consistent with the enrichment of subcellular compartmentalisation terms observed in the phosphoproteomics data (Fig. 1e). Further, a curated panel of pDCM-relevant proteins confirmed coordinated dysregulation across sarcomeric, calcium-handling, G-protein-coupled receptor (GPCR) and NRG1–ERBB modules, with NRG1–ERBB components showing consistent suppression (Fig. 2i). GO BP enrichment recovered oxidative phosphorylation and calcium-mediated contraction as donor-enriched (Fig. 2j). Cytoskeletal remodelling, TGFβ response and collagen fibril organisation were enriched in pDCM hearts (Fig. 2k). PI3K/AKT suppression, EGFR downregulation and ECM organisation were the dominant pDCM-enriched pathways (Fig. 2l). This signature was reproducible across the four major disease aetiologies when analysed independently (Extended Data Fig. 5). We conclude that the proteome landscape in pDCM converges on sarcomeric dysregulation, reduced abundance of NRG1–ERBB–PI3K/AKT pathway components and increased TGFβ-associated fibrotic programmes across aetiologies.

**Fig. 2.**
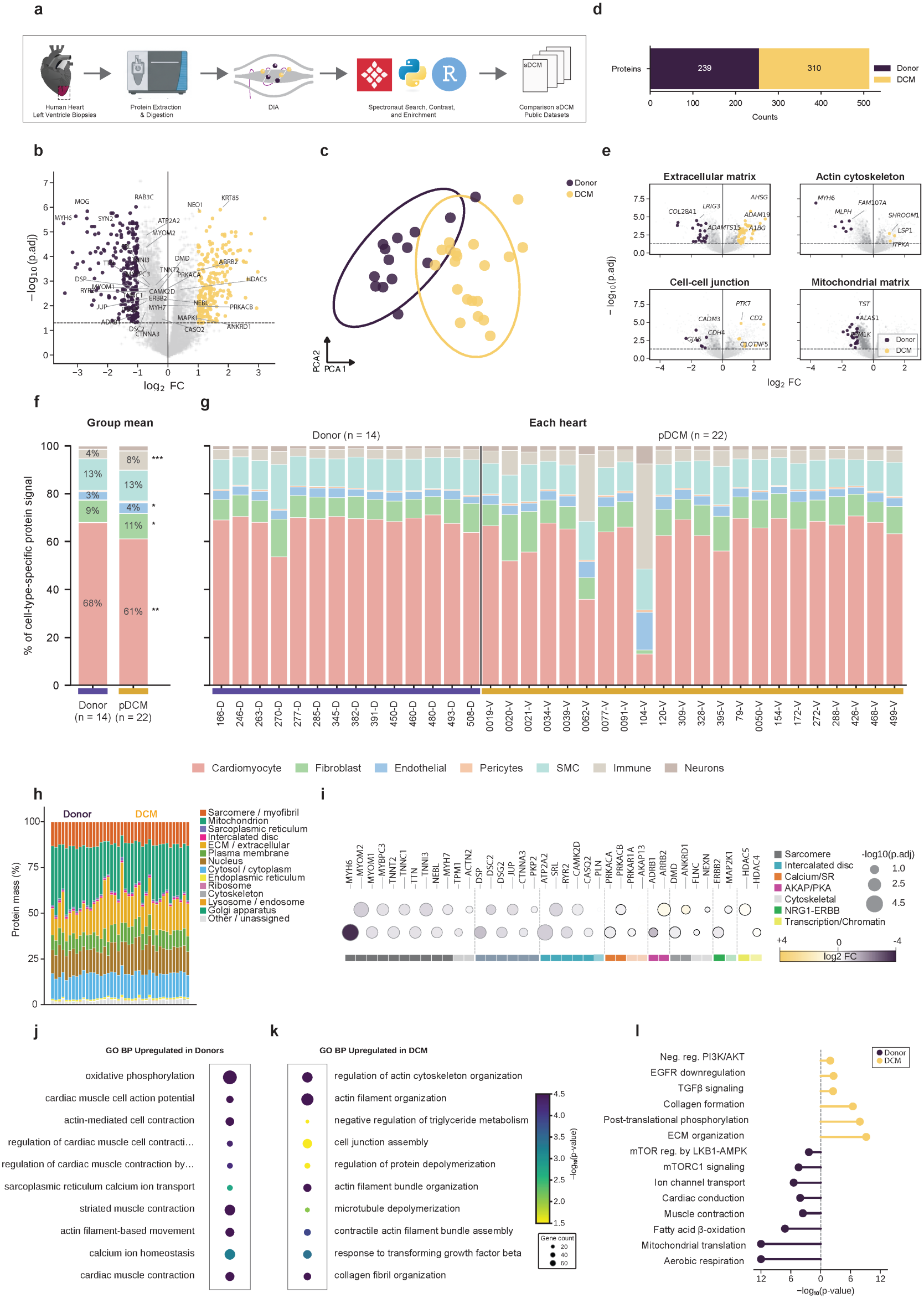
Human pDCM proteomics confirms convergent extracellular matrix remodelling and reduced ERBB pathway proteins. **a**, Experimental graphical workflow. **b**, Volcano plot of all proteins (pDCM vs donor). Gold, enriched in pDCM (adj. *P* < 0.05, log_2_FC > 1); purple, enriched in donor (adj. *P* < 0.05, log_2_FC < −1); grey, non-significant. **c**, PCA of all samples on the full proteomic level (gold, pDCM; purple, donor). **d**, Total differentially expressed proteins enriched in donor (purple) or pDCM (gold) (adj. *P* < 0.05, |log_2_FC| > 1). **e**, GO cellular-component volcano plots for the extracellular matrix, actin cytoskeleton, cell–cell junction and mitochondrial matrix compartments. **f**, Cell-type composition of the proteome: mean share of cell-type-specific protein signal per cell type in donor (n = 14) and pDCM (n = 22) hearts; \**P* < 0.05, \*\**P* < 0.01, \*\*\**P* < 0.001 (two-sided Mann–Whitney test, pDCM vs donor). **g**, Cell-type composition of each heart (purple bar, donor; gold bar, pDCM). Each protein was assigned to the cell type in which its gene is specifically expressed in paediatric heart snRNA-seq (> 2.5-fold the second-highest cell type) and weighted by its mass spectrometry intensity; plasma proteins were excluded. Values are shares of protein signal, not cell numbers. **h**, Cellular compartment composition of the cardiac proteome. Stacked bar shows the percentage contribution of each subcellular compartment to total protein mass per sample (donor, left; pDCM, right), annotated by GO cellular component. **i**, Bubble heatmap of representative pDCM-relevant proteins grouped by functional category (sarcomere, intercalated disc, calcium/SR, AKAP/PKA, cytoskeletal, NRG1–ERBB, transcription/chromatin); dot size encodes −log_10_ (adj. *P*); colour encodes log_2_FC (gold, up in pDCM; purple, up in donor); category colour bar shown. **j-k**, GO Biological Process dot plots for donor-enriched (**j**) and pDCM-enriched (**k**) proteomes; dot size encodes gene count, colour encodes −log_10_ (*p*-value). **l**, Reactome pathway enrichment lollipop plot; x-axis, −log_10_(*p*-value); purple, enriched in donor; gold, enriched in pDCM.

### pDCM iPSC-derived cardiac proteomes resemble patient pDCM signalling

To establish a system to study early signalling events in the pathogenesis of pDCM, we generated isogenic iPSC pairs harbouring variants in *TPM1* (c.475G>A;p.Asp159Asn; *TPM1*^mut^), *DSP* (*c*.*4246_4247del; p*.*Leu1416AsnfsTer23; DSP*^*mut*^), *TNNT2* (c.629_631del; *TNNT2*^*mut*^) and *TTN* (c.72663delA;p.Pro24223LeufsTer9; *TTN*^*mut*^), which are known pathogenic drivers of genetic pDCM. Lines were differentiated into 2D cardiac monolayers (D15) and 3D human cardiac organoids (hCOs; D22, D30), enabling temporally resolved profiling across maturation stages (Fig. 3a, Supplementary Fig. 3, Extended Data Fig. 6). Unsupervised clustering separated pDCM from isogenic controls in both formats, resolved further by genotype and maturation stage, indicating the proteome captures both a shared disease signature and mutation-specific remodelling (Supplementary Fig. 3). Differential abundance analysis (adj. P < 0.05, |log_2_FC| > 1) identified the largest proteome remodelling in iPSC cardiac monolayers from *DSP*^*mut*^ (482 upregulated in pDCM; 209 downregulated in pDCM) and *TPM1*^*mu*t^ (296 upregulated in pDCM; 372 downregulated in pDCM) lines, with *TNNT2*^*mut*^ (68 upregulated in pDCM; 173 downregulated in pDCM) and *TTN*^*mut*^ (26 upregulated in pDCM; 39 downregulated in pDCM) lines displaying the fewest differences (Fig. 3b). With maturation the responses diverged, *TPM1*^*mut*^ hCOs retained an extensive dysregulated signal (1,355 proteins), the *TTN*^*mut*^ hCOs signature expanded (183 proteins), whereas *DSP*^*mut*^ and *TNNT2*^*mut*^ organoids displayed fewer changes at the protein level in hCOs compared to cardiac monolayers (46 and 114, respectively), suggesting there is a level of compensation with cardiac maturation *in vitro*.

**Fig. 3.**
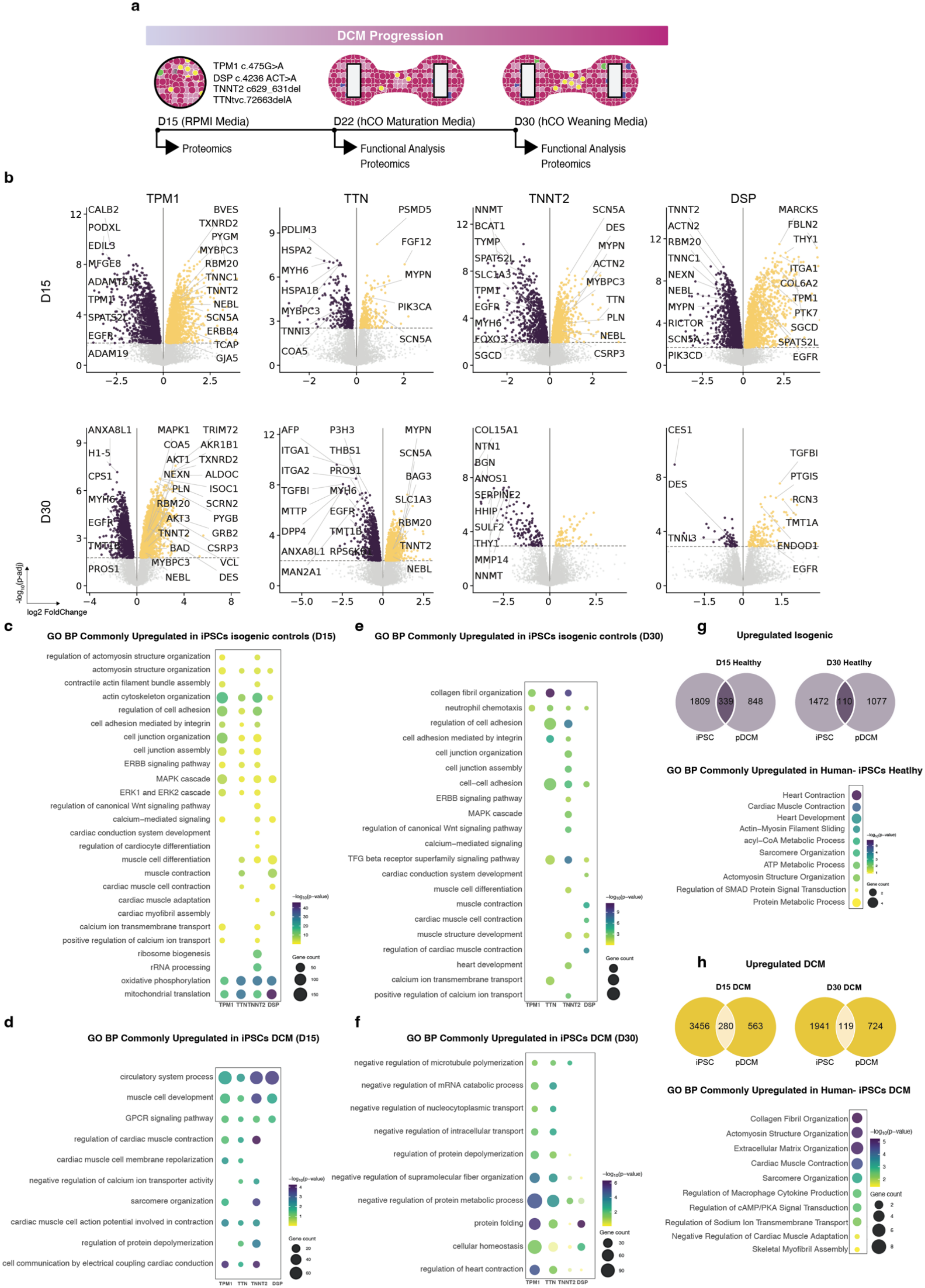
iPSC-cardiac monolayers and organoids recapitulate core proteomic signatures in pDCM. **a**, Schematic of the iPSC pDCM models across cardiac differentiation timepoints. **b**, Volcano plots of differentially abundant proteins (pDCM vs isogenic control) for each genotype (*TPM1, TTN, TNNT2, DSP*) at D15 (top row) and D30 (bottom row). Gold, enriched in pDCM (adj. *P* < 0.05; log_2_FC > 1); purple, enriched in isogenic control (adj. *P* < 0.05; log_2_FC < −1); grey, non-significant. **c**, GO Biological Process dot plot of terms commonly upregulated in iPSC isogenic controls at D15, compared across the four genotypes (*TPM1, TTN, TNNT2, DSP*). Dot size encodes gene count; colour encodes −log_10_ (*p*-value). **d**, GO Biological Process dot plot of terms commonly upregulated in pDCM iPSCs at D15, compared across the four genotypes. **e**, GO Biological Process dot plot of terms commonly upregulated in iPSC isogenic controls at D30. **f**, GO Biological Process dot plot of terms commonly upregulated in pDCM iPSCs at D30. **g**, Top, Venn diagram comparing proteins upregulated in non-diseased iPSCs at D15 and D30 versus non-diseased samples. Bottom, GO Biological Process terms commonly upregulated in human and iPSC non-diseased/control samples, ranked by −log_10_ (*p*-value); dot size encodes gene count. **h**, Top, Venn diagrams comparing proteins upregulated in pDCM iPSCs at D15 and D30 versus pDCM tissue p. Bottom, GO Biological Process terms commonly upregulated in human and iPSC pDCM samples, ranked by −log_10_ (*p*-value); dot size encodes gene count.

pDCM upregulated proteins at D15 were dominated by a metabolic-remodelling signature most prominent in *TPM1*^*mut*^ and, more modestly, *TTN*^*mut*^ and *TNNT2*^*mut*^ (Fig. 3c,d). GO BP terms converged across these three genotypes on actomyosin organisation, cell adhesion, ERBB and MAPK/ERK signalling, and calcium-mediated signalling (Fig. 3c). *DSP*^*mut*^ did not share this ERBB and MAPK/ERK signature but was enriched for metabolic processes such as mitochondrial translation and oxidative phosphorylation (Fig. 3c), a module shared with *TPM1*^*mut*^ and *TNNT2*^*mut*^, demonstrating that DSP^*mut*^ follows a distinct disease trajectory from the other three genotypes even at this early timepoint (Extended Data Fig. 6e, f). By D30 (Fig. 3e, f), isogenic control-enriched terms shifted toward extracellular-matrix and developmental programmes, with genotype-specific patterns: ERBB/MAPK/ERK signalling remained control-enriched specifically in *TNNT2*^*mut*^, while cardiac conduction and contraction terms were control-enriched specifically in comparison to *DSP*^*mut*^. The pDCM-enriched proteome across genotypes reflected coordinated loss of contractile/metabolic programmes and gain of a remodelling programme (Fig. 3g, h). Together, these data show that iPSC-cardiac models reproduce some of the structural, metabolic and signalling changes observed in end-stage pDCM myocardium, while also revealing genotype-specific trajectories, most notably in *DSP* cardiomyopathy which engages a distinct ECM/inflammatory programme.

### iPSC cardiac monolayers and hCOs recapitulate genotype-specific and convergent pDCM phosphoproteomic signatures

We next performed phosphoproteomic profiling of our pDCM iPSC cohort and corresponding isogenic controls in 2D cardiac monolayers (D15) and hCOs (D30) (Fig. 4a, b; Supplementary Fig. 4). As in human myocardium, most phosphosites were functionally uncharacterised: of 7,599 sites, 784 (10.3%) had a known function, 118 of which were identified by our own literature curation, while 522 (6.9%) had not been previously reported (Extended Data Fig. 7). At D15, large numbers of phosphosites were differentially regulated in pDCM samples across all iPSC genetic models (total phosphosites = 3548 downregulated in pDCM and 3,041 upregulated in pDCM; adj. P < 0.05; |log_2_FC| > 1). Across specific iPSC genetic models, 1,544 phosphosites were upregulated and 1,765 downregulated in *TPM1*^*mut*^, 8 phosphosites were upregulated and 32 downregulated in *TTN*^*mut*^, 43 phosphosites were upregulated and 53 downregulated in *TNNT2*^*mut*^, and 1,446 phosphosites were upregulated and 1,698 downregulated in *DSP*^*mut*^ (Fig. 4b; Extended Data Fig. 8a). After hCO maturation at D30, 1,741 phosphosites were upregulated in isogenic controls and 1,736 phosphosites were upregulated in pDCM across all iPSC genetic models. Across specific iPSC genetic models, 1,300 phosphosites were upregulated and 1,398 downregulated in *TPM1*^*mut*^ and 435 phosphosites were upregulated and 342 downregulated in *TTN*^*mut*^. In contrast, *TNNT2*^*mut*^ and *DSP*^*mut*^ hCOs displayed markedly reduced differential phosphorylation (Fig. 4b; Extended Data Fig. 8b). Uniform manifold approximation and projection (UMAP) clustering confirmed genotype- and timepoint-specific phosphoproteome responses (Extended Data Fig. 8c).

**Fig. 4.**
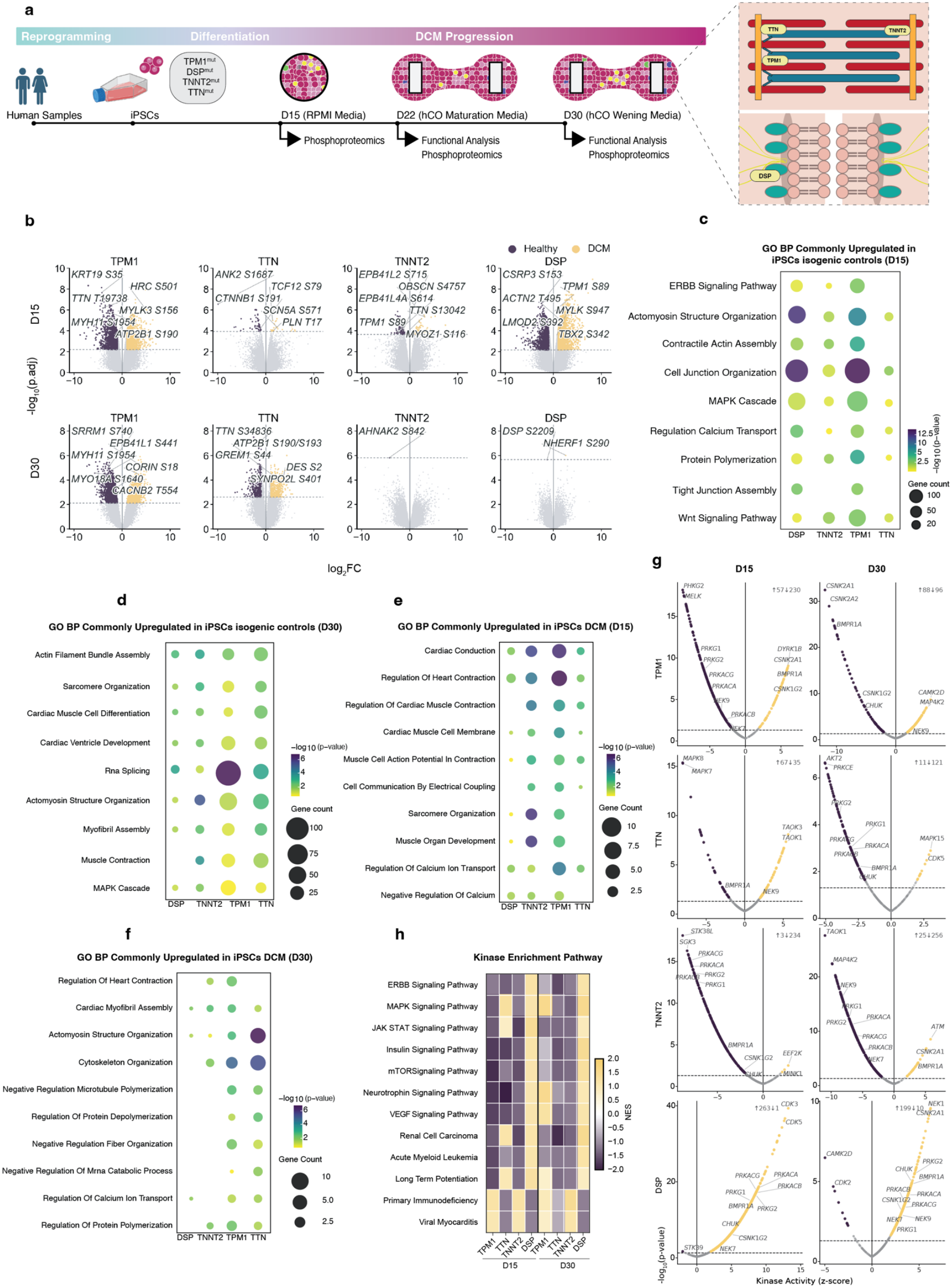
iPSC-cardiomyocyte and cardiac organoid phosphoproteomics reveal genotype-specific and convergent pDCM signalling. **a**, Experimental workflow. Human iPSC lines carrying pathogenic variants in TPM1 (c.475G>A;p.Asp159Asn), DSP (c.4246_4247del), TNNT2 (c.629_631del) or TTN (c.72663delA;p.Pro24223LeufsTer9), alongside isogenic controls, were differentiated into 2D cardiomyocyte monolayers (D15, RPMI media) and 3D cardiac organoids (hCOs; D22 maturation media, D30 weaning media). Phosphoproteomics was performed at D15 and D30. Right, schematic of the sarcomeric (TTN, TNNT2, TPM1) and intercalated-disc (DSP) localisation of the four disease genes within the cardiomyocyte. b, Volcano plots of differentially phosphorylated sites (pDCM vs isogenic control) for each genotype (TPM1, TTN, TNNT2, DSP) at D15 (top) and D30 (bottom). Gold, enriched in pDCM (adj. P < 0.05, log_2_FC > 1); dark purple, enriched in isogenic control (adj. P < 0.05, log_2_FC < −1); grey, non-significant. Representative genes are labelled. c, GO Biological Process terms commonly upregulated in isogenic non-diseased controls at D15, compared across the four genotypes. Dot size encodes gene count; colour encodes −log_10_(p-value). d, GO Biological Process terms commonly upregulated in isogenic non-diseased controls at D30 (hCOs). Dot size encodes gene count; colour encodes −log_10_(p-value). e, GO Biological Process terms commonly upregulated in pDCM at D15, compared across the four genotypes. Dot size encodes gene count; colour encodes −log_10_(p-value). f, GO Biological Process terms commonly upregulated in pDCM at D30, compared across the four genotypes. Dot size encodes gene count; colour encodes −log_10_(p-value). g, Kinase activity rank plots (kinase activity z-score vs rank) for each genotype (TPM1, TTN, TNNT2, DSP; rows) at D15 (left) and D30 (right); purple, non-diseased-enriched; gold, pDCM-enriched; dashed line, significance threshold. Representative kinases are labelled. h, Heatmap of kinase pathway enrichment (normalised enrichment score, NES) across the four genotypes at D15 and D30. Gold, enriched in pDCM; purple, enriched in non-diseased/control.

GO BP enrichment analysis of D15 phosphosites showed shared isogenic-control upregulation of ERBB signalling, actomyosin organisation, cell-junction organisation, MAPK cascade and calcium-transport regulation (Fig. 4c). D30 hCO phosphoproteomes converged on actin filament bundle assembly, sarcomere organisation, cardiac muscle cell differentiation, RNA splicing, actomyosin structure organisation, and MAPK cascade (Fig. 4d). Cardiac-specific GO terms, conduction, contraction regulation, electrical coupling, sarcomere organisation and calcium signalling, were dysregulated across all four pDCM lines (Fig. 4e, f).

Substrate-based kinase inference (Fig. 4g) identified suppression of the AGC kinases AKT1/2, SGK3 and RPS6KB1 in *TPM1*^*mut*^ and *TNNT2*^*mut*^ models at both timepoints and in *TTN*^*mut*^ hCOs at D30. In contrast, the *DSP*^*mut*^ model had a broadly inverted kinase profile compared to variants in the core sarcomeric proteins *TPM1*^*mut*^, *TNNT2*^*mut*^ and *TTN*^*mut*^. Casein kinase 2 (CSNK2A1/A2) and MAPK7/8/9 activities were genotype- and stage-dependent. Reactome Pathway enrichment showed ERBB, mTOR, insulin and VEGF signalling enriched in isogenic control conditions in 3 of 4 genotypes at both timepoints, excluding DSP which displayed pro-inflammatory and fibrotic signatures (Fig. 4h).

Convergence across pDCM models was better captured at the kinase-activity than phosphoprotein level. Phosphoprotein correlations across the eight genotype-timepoint datasets were weak (Spearman ρ = −0.33 to 0.53), reflecting substantial genotype- and maturation-stage-specific divergence at the level of individual phosphosites (Extended Data Fig. 8d). However, kinase activity correlations showed a clearer relationship, with strong positive concordance between *TNNT2*^*mut*^ D30 and *TPM1*^*mut*^ D15 (ρ = 0.70) and between *TPM1*^*mut*^ D30 and *TTN*^*mut*^ D30 (ρ = 0.53), and strong anti-correlation of *DSP*^*mut*^ D15 with *TNNT2*^*mut*^ D15 (ρ = −0.77) and *TPM1*^*mut*^ D30 (ρ = −0.56) (Extended Data Fig. 8e). Together, these data demonstrate that, except for *DSP*^*mut*^, pDCM iPSC models converge on a shared kinase-driven phosphorylation programme dominated by suppressed ERBB-PI3K-AKT-S6K/SGK and contractile signalling (Figs. 1 and 2; Extended Data Fig. 8f).

### Convergent kinome characterisation across human and iPSC pDCM cardiac models

To test whether human pDCM kinase signalling is recapitulated in the iPSC models, we compared kinase activities between the pDCM cohort and iPSC-cardiac models for each of the four genotypes at both timepoints (Fig. 5a, b). Correlations were markedly stronger for non-diseased-enriched/isogenic controls than disease-enriched kinases at both timepoints. Across shared kinases, integrated kinase activity was positively correlated between the two systems, with the strength of this correlation increasing from D15 to D30 (Spearman ρ = 0.22, D15; ρ = 0.42, D30; n = 410 shared kinases; Fig. 5c, d), indicating convergence strengthens with iPSC-cardiac maturation. The conserved signal was dominated by suppression in pDCM: 336 (D15) and 296 (D30) kinases were non-diseased-enriched in both systems, compared with 115 and 118 disease-enriched kinases (Fig. 5a). The non-diseased-enriched core comprised cyclic-nucleotide kinases (PRKACA/B/G, PRKG1/2) and the PI3K–AKT–mTOR effector layer (AKT1–3, RPS6KB1/2, PKC isoforms and PAK1–6; Fig. 5c, e); the smaller disease-enriched core comprised stress/remodelling kinases (NEK7/9, CSNK2A1/2, CHUK) including BMPR1A (Fig. 5c, e). Embedding the 410 shared kinases by activity profile showed kinase families predicted cross-system behaviour. The non-diseased-enriched cluster was dominated by the AGC family, consistent with shared cyclic-nucleotide regulation, while disease-enriched kinases (NEK7, NEK9, CHUK, CSNK1G2) formed a distinct cluster (Fig. 5e). Pathway enrichment of inferred kinase activity across the shared kinome (Fig. 5f) identified concordant suppression of ERBB2, GPCR, ERK/MAPK and mTOR signalling as the dominant non-diseased-enriched signature at both timepoints, with BMP, TGF-β, Wnt and NODAL signalling concordantly disease-enriched. ERBB pathway kinases (AKT1–3, RPS6KB1/2 and PAK1–6) were also consistently among the most non-diseased-enriched kinases (Fig. 5g, h).

**Fig. 5.**
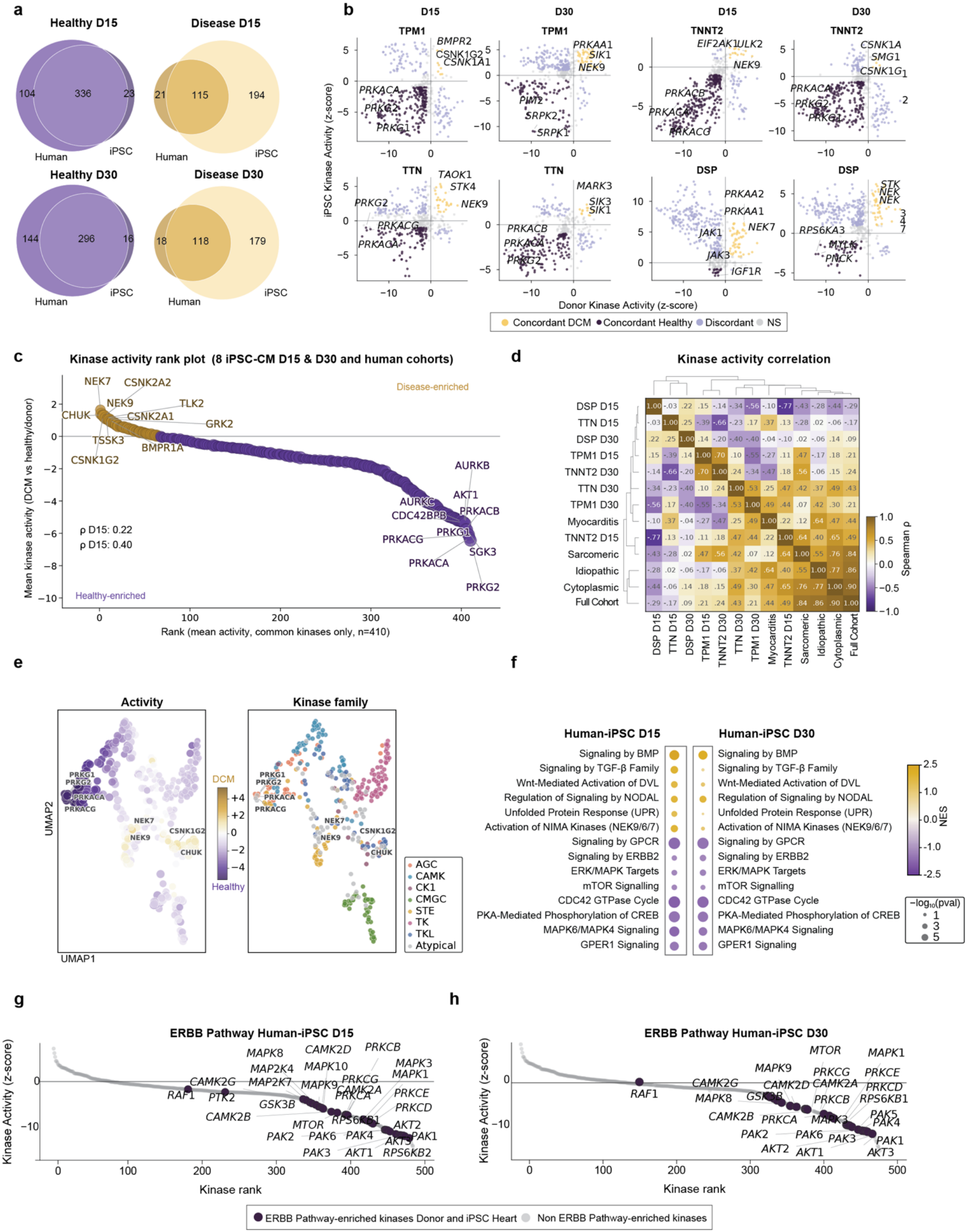
Kinase activity concordance between human dilated cardiomyopathy and iPSC-cardiomyocyte models including pathway-level signalling convergence. a, Venn diagrams of kinases classified as Non-diseased- or Disease-enriched (P < 0.05 in ≥1 dataset; union across the human pDCM cohort and, separately, across 4 iPSC-CM genotypes: TNNT2, DSP, TTN, TPM1), by timepoint (D15, top; D30, bottom) and direction (Non-diseased, purple; Disease, gold). b, Kinase activity (z-score) in donor/human tissue versus the matched iPSC-CM genotype, for TPM1, TTN, TNNT2 and DSP at D15 and D30. Gold, concordant pDCM; dark purple, concordant non-diseased; light purple, discordant; grey, not significant (NS). c, Kinase activity rank plot for kinases with activity data in all 8 iPSC-CM datasets (D15, D30) and 5 human cohorts (n = 410 kinases), ranked by mean activity (pDCM versus non-diseased/donor, z-score). Gold, disease-enriched; purple, non-diseased-enriched. d, Spearman correlation of kinase activity across all 13 datasets (8 iPSC-CM genotype–timepoint combinations, 5 human cohorts), using the 410 common kinases. Rows and columns hierarchically clustered. e, UMAP of the 410 common kinases by activity profile across all 13 datasets, coloured by mean activity (left) and kinome family (AGC, CAMK, CK1, CMGC, STE, TK, TKL, atypical; Manning classification; right). f, Pathway enrichment of mean kinase activity (5 human cohorts plus matched iPSC-CM genotypes) at D15 (left) and D30 (right). Dot colour, NES (gold, pDCM; purple, non-diseased); dot size, -log_10_(p-value). g-h, Kinase activity rank plots for Human–iPSC D15 (**g**) and D30 (**h**); ERBB pathway kinases highlighted in dark purple.

In parallel, we used Geneformer, a transfer-learning model pre-trained on 104 million human single-cell transcriptomes^21,22^, which we fine-tuned on single-nucleus transcriptomes from paediatric and adult DCM and non-diseased hearts, to discriminate non-diseased from DCM states in cardiomyocytes, fibroblasts and endothelial cells^21^ (Extended Data Fig. 9a). Genes whose overexpression shifted cells toward a DCM state included MAP3K6, MAP3K3, ACVR2B, and ROCK2 among others, while genes whose overexpression shifted cells toward a non-diseased state included SYK, PDK1, PRKCB and MAP3K8 (Extended Data Fig. 9b). Comparing these predictions against measured kinase inference across the human and iPSCs datasets showed 47% overall concordance (80 out of 172 kinases) in cardiomyocytes, 39% in fibroblasts (44 out of 113 kinases) and 44% in endothelial cells (67 out of 153 kinases; Extended Data Fig. 9c, d). This concordance was highly asymmetric by predicted direction, protective Geneformer predictions were consistent with inferred kinase activity in 86% of cases in cardiomyocytes (59 out of 69 kinases), 84% in fibroblasts (32 out of 38 kinases) and 83% in endothelial cells (53 out of 64 kinases) (Extended Data Fig. 9c). In contrast, pDCM-driving Geneformer predictions were corroborated by kinase inference in only 20% of cases in cardiomyocytes (21 out of 103 kinases), 16% in fibroblasts (12 out of 75 kinases) and 16% in endothelial cells (14 out of 89 kinases) (Extended Data Fig. 9d). Mapping inferred kinase activity onto the NRG1–ERBB cascade showed that downstream signalling is suppressed in pDCM from receptor to effector: ERBB2 (−1.42), ERBB4 (−2.68), RAF1 (−2.34), MAP2K1 (−2.06), MAPK3 (−2.87) and MTOR (−3.23), and Geneformer predicts MAP2K1, MAPK3 and MTOR as protective kinases that shift DCM toward a non-diseased state (Extended Data Fig. 9e). Collectively, the human myocardial and iPSC-cardiac (phospho)proteomes (Figs. 1 and 5) and *in silico* perturbation (Extended Data Fig. 9) identify suppression of ERBB signalling and its downstream effector kinases as a cross-system feature of pDCM, present in iPSC models and in pDCM human samples. Thus, restoration of suppressed ERBB signalling in pDCM may be beneficial.

### NRG1β reactivates ERBB signalling and rescues contractile function in diverse genetic forms of pDCM

Given that ERBB pathway signalling was suppressed in pDCM in both human tissue and iPSC models (Figs. 1 and 5), we next tested whether we could rescue the pDCM phenotype by delivering the ERBB ligand NRG1β. AAV-NRG1β-treated 2D cardiac monolayers across four pDCM genotypes and one control line (*TPM1, TTN, TNNT2, DSP* and PB10.5 control) showed consistent improvements in contractile amplitude relative to empty-vector controls from 24–72 h (Fig. 6a, b). In *TPM1*-mutant pDCM hCOs, contractile force recovered from 50 μN to ∼200 μN by 96 h post-transduction with AAV6-NRG1β, approaching control levels (Fig. 6c, d), while co-administration of the ERBB2 inhibitor TAK-165 abolished this rescue (Fig. 6e), confirming an ERBB2-dependent mechanism. Recombinant human NRG1 (rhNRG1) similarly increased contractile force in *TPM1*^*mut*^ hCOs (Extended Data Fig. 10a-d). rhNRG1-mediated increases in contractile force were not affected by the CDK4/6 inhibitor palbociclib, suggesting this positive inotropic effect occurs independently of the known pro-proliferative effects of NRG1^23^ (Extended Data Fig. 10a-d). rhNRG1-mediated increases in contractile force were not further exacerbated by known inotropes (Extended Data Fig. 10a-d).

**Fig. 6.**
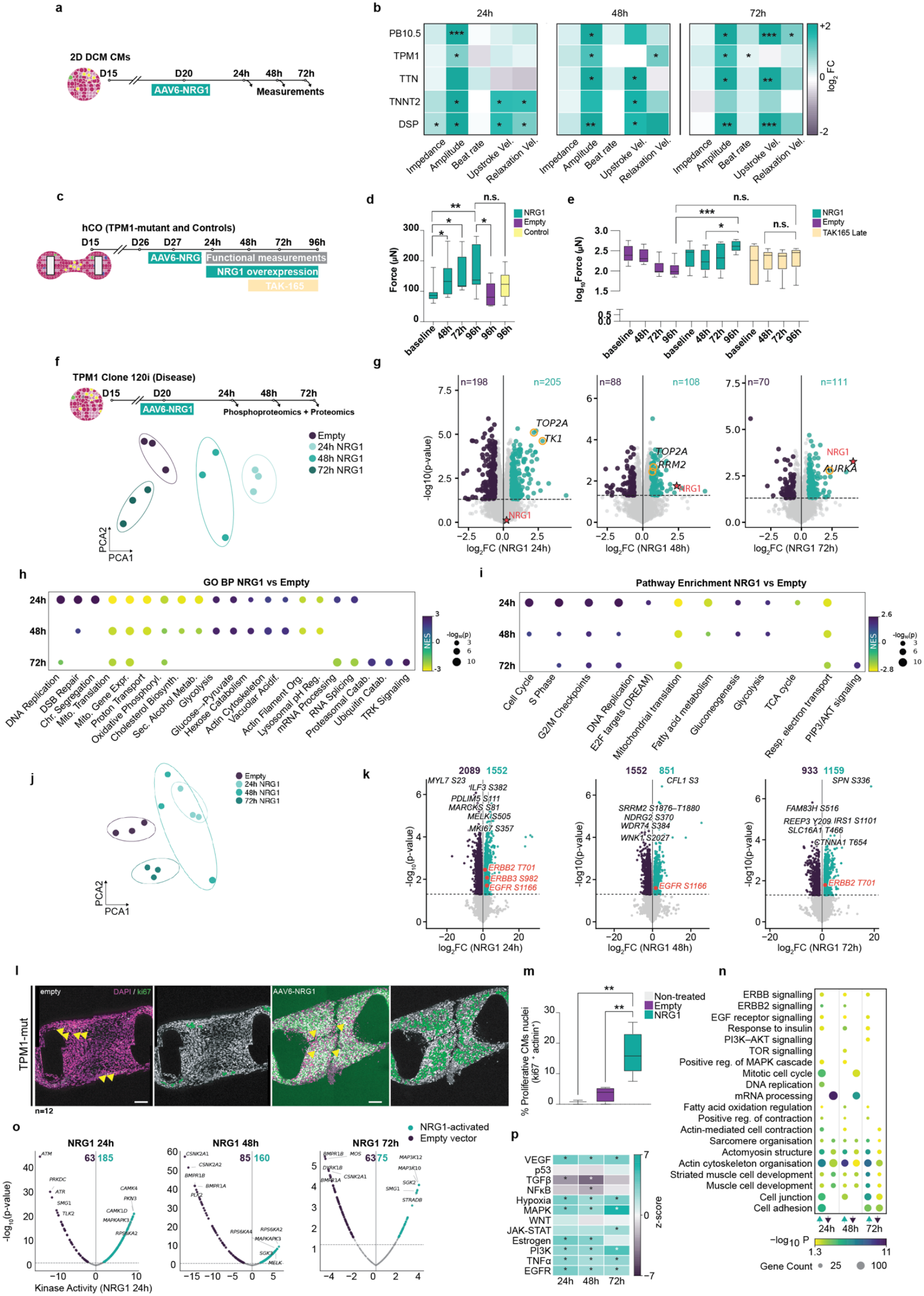
NRG1β reactivates ERBB signalling and rescues contractile function in iPSC-derived cardiac models of pDCM. **a**, Schematic of the 2D pDCM iPSC-CM experiment: AAV6-NRG1β or empty vector transduction at D20, with functional measurements at 24, 48 and 72 h. **b**, Heatmap of functional measurements in NRG1- and empty-treated 2D cardiac monolayers across pDCM genotypes (PB10.5 [n = 24/24], TPM1 [n = 16/8], TTN [n = 16/8], TNNT2 [n = 12/12], DSP [n = 12/12]; NRG1/empty) and timepoints (*P < 0.05, **P < 0.01). **c**, Schematic of the hCO experiment: TPM1-mutant and control hCOs transduced at D26 with AAV6-NRG1β, empty vector, or NRG1β + TAK-165 (ERBB2i, added at 48 h), with functional measurements from 24 to 96 h. d, Contractile force over 96 h, NRG1β vs. empty vs. control (*P < 0.05, **P < 0.01). **f**, Schematic of the TPM1 2D monolayer time-course for proteomics and phosphoproteomics, **g**, Volcano plots of differentially expressed proteins in NRG1β- vs. empty-treated TPM1 monolayers at 24, 48 and 72 h (P < 0.05, |log_2_FC| > 0.5; NRG1 starred; proliferation proteins circled). h, Volcano plots of differentially expressed proteins in NRG1- vs. empty-treated pDCM TPM1 monolayers at 24, 48, and 72 h (P < 0.05, |log_2_FC| > 0.5; NRG1 starred; proliferative proteins circled in yellow). **i**, GO Biological Process enrichment across the time course (dot colour, NES; dot size, −log10 p-value). i, Pathway enrichment across the same time course, as in h. j, PCA of phosphoproteomic samples over the time course. **k**, Volcano plots of differentially phosphorylated sites, NRG1β- vs. empty-treated, at 24, 48 and 72 h (P < 0.05, |log_2_FC| > 1; ERBB-family sites in red). **l**, Confocal images of Ki67 staining in empty- and NRG1β-treated TPM1 hCOs (n = 12; arrowheads, Ki67^+^ nuclei; scale bar, 200 μm). m, Percentage of proliferative (Ki67^+^/α-actinin^+^) CMs in non-treated, empty- and NRG1β-treated hCOs (**P < 0.01). **n**, GO Biological Process over-representation of phosphoproteins with increased (teal arrow) or decreased (purple arrow) phosphorylation, NRG1β vs. empty, at 24, 48 and 72 h (sites P < 0.05, |log_2_FC| > 1), **o**, Kinase activity (z-score) per timepoint (teal, NRG1β-activated; purple, higher in empty vector). **p**, Kinase-pathway activity (z-score signalling pathways, NRG1β vs. empty, per timepoint (*P < 0.05; teal, NRG1β-activated; purple, higher in empty vector).

To resolve the temporal signalling response, we profiled the phosphoproteome and proteome of *TPM1*^*mut*^ pDCM monolayers at 24, 48 and 72 h post-transduction (Fig. 6f; Supplementary Figs. 5 and 6). NRG1β-treated cells resolved into a distinct 24–72 h trajectory, with hundreds of proteins differentially regulated relative to empty vector (Fig. 6g; P < 0.05, |log_2_FC| > 0.5). The 24 h response was dominated by cell-cycle/DNA-replication machinery (TOP2A, TK1, RRM2), shifting by 72 h toward NRG1 itself and AURKA mirrored by GO enrichment, DNA replication and chromosome segregation at 24 h, cytoskeletal reorganisation at 48 h, and mRNA processing/proteasomal turnover by 72 h (Fig. 6h, i), with PI3K– AKT signalling activation emerging only at 72 h.

The phosphoproteome showed a parallel temporal trajectory (Fig. 6j, k), consistent with rapid, transient NRG1 signalling activation at 24 h, a dampening phase at 48 h, and sustained late-phase compensation at 72 h. As in human and iPSC models, most NRG1β-regulated phosphosites were functionally uncharacterised: of 5,897 sites, 571 (9.7%) had a known function, 89 of which were identified by our own literature curation, and 567 (9.6%) had not been recorded previously (Extended Data Fig. 10e– h). NRG1β signalling was associated with regulation of ERBB receptor/scaffold sites (*ERBB2* T701, *GAB1* S355/S361), which rose within 24 h and again at 72 h, AKT hydrophobic-motif phosphorylation (*AKT1* S473), which rose from 48 h and was highest at 72 h, regulation *of IRS1* S1101/S1223, which rose at all three timepoints, and regulation of mTORC1 effector sites, which rose at specific timepoints (*RPS6* S236/S240 at 24 and 48 h; *EIF4EBP1* S65 at 72 h; Fig. 6k). The NRG1β response comprised a 24 h mitotic programme (*CDK1, MKI67, MCM2*) that correlated with increased Ki67^+^ cardiomyocytes (Fig. 6i, l, m) and resolved by 72 h, followed by sustained ERBB–PI3K scaffold and sarcomeric-protein phosphorylation (LMOD2, SYNPO2L) coinciding with recovery of contractile force (Fig. 6n). This trajectory mirrored the signature that was suppressed in human pDCM and iPSC models, showing kinase-pathway analysis activation of the ERBB–PI3K–AKT–mTOR and AKT–S6K–SGK axes at all three timepoints and of PKA/PKG at 24–48 h, with reduced TGF-β/BMP receptor kinase activity (Fig. 6o–p). Together, these data show that NRG1β re-establishes the ERBB–PI3K–AKT signalling axis in iPSC-models of pDCM, driving coordinated reactivation of cardiac signalling and contractile function in an ERBB2-dependent manner. Because this axis converges across genotypes independently of the causal mutation (Fig. 5), these findings nominate NRG1-ERBB reactivation as a candidate mutation-agnostic therapeutic target in pDCM.

## Discussion

Here we provide a comprehensive phosphoproteomic resource of pDCM capturing signalling signatures across diverse disease aetiologies, genotypes and developmental stages. Integrative analysis of primary human tissues and iPSC cardiac models identified genotype-specific and convergent signalling signatures underlying pDCM, including suppression of ERBB–PI3K–AKT kinase signalling. Restoration of this signalling axis via exogenous delivery of NRG1β restored cardiac function in four independent genetic models of pDCM caused by mutations in *TPM1, TNNT2, TTN* and *DSP*. Thus, NRG1-ERBB signalling is an aetiology-agnostic therapeutic target in pDCM, which is the leading cause of heart failure and heart transplantation in children.

Our understanding of pDCM has been built predominantly on transcriptomics of the human heart^24–30^, but mRNA abundance is a poor proxy for post-translational modifications and signalling^31^. Prior human phosphoproteomic studies focused on adult ischaemic and non-ischaemic cardiomyopathies^11,18,19^ whilst the pDCM phosphoproteome remained to be characterised. Leveraging recent advances in high-sensitivity mass spectrometry, the current study resolved 51,403 unique phosphosites, revealing a previously unappreciated degree of protein phosphorylation in the human heart (Extended Data Figs. 2, 7 and 10). Importantly, these findings resolved activity across all major kinome branches (TK, TKL, STE, CK1, AGC, CAMK, CMGC) in human heart tissue. Moreover, we demonstrate that kinase inference in iPSC cardiac models recovers most of the differentially active human kinome (ρ = 0.42 at D30; n = 410), thus establishing iPSC cardiac models as a faithful, scalable proxy for the human cardiac kinome.

Integrative analysis of left ventricular tissue and iPSC cardiac models enabled interrogation of signalling changes underlying pDCM from the earliest stages of cardiac differentiation to end-stage disease. These studies uncovered core signalling networks that were perturbed in pDCM across a diverse range of aetiologies. In particular, pDCM was characterised by suppression of ERBB– PI3K–AKT, PKA/PKG and Aurora kinase signalling, alongside increased pro-fibrotic TGF-β/BMP signalling. Since kinases and growth-factor receptors are among the most druggable classes in the human proteome^32^, a key finding of the current study was that suppression of ERBB–PI3K–AKT signalling is a convergent feature of pDCM. NRG1β is a paracrine growth factor with essential roles in cardiac development and adult homeostasis. NRG1β binds to epidermal growth factor receptors including ERBB4 in the heart, which forms heterodimers with ERBB2, which itself does not bind ligands. Upon binding to ERBB4/ERBB2 heterodimers, NRG1β drives PI3K/AKT signalling to enhance cardiomyocyte survival^33^, growth^34^, proliferation^35,36^ and contractility^37^. The requirement for this axis in maintaining ventricular function is established genetically. Cardiomyocyte-restricted deletion of *Erbb2* in mice produces dilated cardiomyopathy with chamber dilation, wall thinning and reduced contractility^38,39^. Administration of NRG1β improves cardiac performance and prolongs survival in rodent models of ischaemic, dilated and viral cardiomyopathy while leaving haemodynamics and contractility unchanged in normal animals^40^, and restores fractional shortening and limits chamber dilation in post-infarction swine^41^. These functional gains are accompanied by changes at several mechanistic levels: NRG1β induces cardiomyocyte cell-cycle activity and sustained rise in ejection fraction with reduced scar size in injured adult mice^35^ and improves survival and function in doxorubicin-treated mice^42^. Recombinant NRG1β has since emerged as an attractive therapeutic target, with clinical evidence that NRG1β3 (Cimaglermin Alfa; NRG1β3) increases ejection fraction in patients with heart failure and systolic dysfunction^23^. Our data suggest that NRG1β might have previously unappreciated therapeutic potential in pDCM which is the most common cause of heart failure in children. We demonstrate that NRG1β rescues cardiac contractile deficits in genetically diverse forms of pDCM, which is associated with restoration of ERBB signalling^43^. Given that recombinant NRG1β is safe in adults with heart failure (NCT03388593), due consideration should be given to expanding the target patient population to include children with DCM.

Although phosphoproteomic signatures were highly concordant in end-stage tissues from sarcomeric, non-sarcomeric, myocarditis-related and idiopathic pDCM, analysis of iPSC models revealed genotype-specific and maturation-dependent alterations in the phosphoproteome. Of particular interest, *DSP*^mut^ iPSC models consistently segregated from other genotypes. In contrast to *TPM1*^*mut*^, *TNNT2*^*mut*^ and *TTN*^*mut*^ models, iPSC-derived cardiac cells harbouring a pathogenic *DSP* variant were associated with loss of desmosomal proteins, extracellular matrix remodelling and a pro-inflammatory signature. Interestingly, although *DSP* loss-of-function variants can cause DCM in children, they are also associated with arrhythmogenic right ventricular cardiomyopathy^44,45^. We have previously shown that *DSP* cardiac organoids do not display arrhythmias and likely model an earlier developmental stage of the DCM disease phenotype^33^. In addition, our phosphoproteomic findings are consistent with recent clinical definitions of DSP cardiomyopathy as a pro-inflammatory and pro-fibrotic cardiomyopathy distinct from other forms of DCM^46^. Nevertheless, despite these molecular differences, NRG1β was still able to boost contractile function in iPSC-derived cardiomyocytes harbouring *DSP* loss-of-function variants. Collectively, these findings suggest that despite distinct developmental trajectories, pDCM ultimately converges on a core NRG1-ERBB signalling network that is amenable to therapeutic intervention.

In summary, this work repositions pDCM from a collection of genetically and mechanistically heterogeneous conditions into a convergent, targetable signalling disorder. We identify the ERBB signalling axis as a therapeutically tractable target in children with DCM and provide proof of concept evidence that NRG1 can functionally rescue contractility defects in genetically diverse iPSC models of pDCM. In addition to the clinical relevance of our findings, this study provides a comprehensive phosphoproteomic resource for the field enabling discovery, mechanistic interrogation and identification of potential drug targets for pDCM.

## Methods

### Study population and ethics

The study comprised 28 children with DCM who received a Ventricular Assist Device (VAD) at The Royal Childrenʼs Hospital and 14 healthy donor hearts as controls. The study was approved by The Royal Childrenʼs Hospital Human Research Ethics Committee (HREC 38192, 16 March 2023). The same approval covers cardiac tissue biobanking and human pluripotent stem cell research. Clinical data were collected retrospectively from the electronic medical records; for donors, only age and sex were available. All participants or their parents or legal guardians gave informed consent, and the study was conducted in accordance with the approved protocols and the guidelines of the National Health and Medical Research Council of Australia.

### Myocardial tissue acquisition

Left ventricular (LV) myocardium from children with DCM was obtained at The Royal Childrenʼs Hospital at the time of VAD implantation for end-stage heart failure, between 2017 and 2023 (n = 28). The tissue was taken from the ventricular apex removed to create the apical opening for the VAD inflow cannula. Control myocardium from healthy donor hearts (n = 14) was obtained by endomyocardial excision from the LV apical region through the mitral valve.

### Human induced pluripotent stem cell line generation

hiPSC lines were generated by Sendai-virus reprogramming of peripheral blood mononuclear cells from patients with inherited dilated cardiomyopathy or from healthy individuals^47^. Pathogenic variants were corrected or introduced by CRISPR– Cas9-mediated homology-directed repair using single-stranded oligodeoxynucleotide templates. TPM1 c.475G>A (p.Asp159Asn; NM_001018005.2) was corrected; TTN c.72663delA (p.Pro24223LeufsTer9; NM_001267550.2) was introduced into the previously described line MCRIi010-A; and DSP c.4246_4247del (p.Leu1416AsnfsTer23; NM_004415.1) was introduced during simultaneous reprogramming and editing of GM04522 fibroblasts (Coriell). All modifications were detected by allele-specific PCR against an introduced synonymous change and confirmed by Sanger sequencing of flanking amplicons. Quality control comprised flow cytometry for TRA-1-60, SSEA4 and OCT3/4, molecular karyotyping (Illumina Infinium CoreExome-24 v1.1 SNP array; Victorian Clinical Genetics Services) and mycoplasma testing. Variant nomenclature was assigned using Mutalyzer.

### Human heart tissue and iPSCs cell lines

iPSC cell lines were maintained in mTeSR Plus (StemCell Technologies) in Matrigel-coated flasks (Millipore) and passaged using ReLeSR (StemCell Technologies).

### 2D Culture, Drug Screening, and CardioExcyte 96 Measurements

iPSC-derived cardiomyocytes were differentiated according to previously described^33,48^. iPSC-derived cardiomyocytes were cryopreserved using a controlled-rate freezer in CryoStor CS10 (Cat #07959; StemCell Technologies) and stored in liquid nitrogen (−196°C) until use. Cells were thawed by warming up vials in a 37°C water bath for 1 minute 30 seconds. Cells were resuspended in 6 volumes of RPMI Base media supplemented with B27+Insulin (RPMI 1640 GlutaMAX, 48 mL, Cat #61870-036; B27+Insulin supplement, 2%, 1 mL, Cat# 17504044; L-ascorbic acid 2-phosphate (AA2P), 0.1%, 50 µL, Cat #A8960-5G; GlutaMAX, 1%, 500 µL, Cat #35050061; Penicillin/Streptomycin, 1%, 500 µL, Cat# 10378-016) and Y-27632 (ROCK inhibitor; Tocris Cat#1254; 1:1000). Cells were centrifuged at 300 × g for 4 minutes. The cell pellet was resuspended in RPMI B27−Insulin supplemented with ROCK inhibitor and seeded onto P6 plates pre-coated with Matrigel, at a density of 2–3 × 10^6^ cardiomyocytes per well.

Media was replaced with RPMI Base plus B27^+^Insulin (without ROCK inhibitor) for the following two days, with daily media changes. To enrich for cardiomyocytes, cells were subjected to metabolic selection via lactate purification for 3 days in glucose-free lactate media (DMEM without glucose, phenol red, glutamine, or sodium pyruvate, 47.8 mL, Cat# A1443001; sodium L-lactate, 0.5%, 250 µL [Cat #L7022-10G Sigma-Aldrich]; GlutaMAX, 1%, 500 µL, [Thermo Fisher Scientific Cat #35050061]; Penicillin/Streptomycin, 1 % 500 µL, [Thermo Fisher Scientific Cat #10378-016]).

Following lactate purification, iPSC-cardiomyocytes were dissociated using 0.05% Trypsin-EDTA (Thermo Fisher Cat# 25300054) for 5–10 minutes and replated onto CardioExcyte 96 NSP-96 plates (Nanion Technologies) pre-coated with fibronectin (1:100 dilution in PBS [Sigma-Aldrich, Cat #F1141]) in RPMI Base plus B27^+^Insulin and ROCK inhibitor (1:1000) using Integra MINI 96 electronic pipette. The following day, media was replaced with 2D maturation media (DMEM without glucose, phenol red, glutamine, or sodium pyruvate, 46.9 mL, Cat #A1443001; B27^−^Insulin conjugated with palmitic acid (B27-Insulin [Thermo Fisher Scientific Cat# A1895601], palmitic acid [Merck, Cat # P0500]) added by shaking 25 µL of 0.1 M palmitic acid per 1 mL B27^−^Ins at 37°C, 1,250 rpm for 2 h; final concentration ∼100 µM], 4%, 2 mL; AA2P, 0.1%, 50 µL, GlutaMAX, 1%, 500 µL,; Penicillin/Streptomycin, 1%, 500 µL,; D-glucose, 1 mM, 50 µL, [Sigma-Aldrich, Cat# G5767]) for 2 days prior to measurement.

Baseline impedance recordings were acquired using the CardioExcyte 96 Control Software (Nanion Technologies; v1.4) at baseline (0 h), 24, 48, and 72 h post-treatment. Kinase inhibitor compound libraries were sourced from Compounds Australia using customised plates from their kinase inhibitor library repository, each compound was ordered in two different concentrations, either 5 and 1 µM. Drug screening plates were centrifuged at 300 × g for 1 minute and compounds were resuspended in 170 µL per well of 2D maturation media using automatic pipetting by TECAN Fluent1080. Subsequent media changes were done using Integra MINI 96 electronic pipette. Media was not replaced during the first 48 h of treatment and was refreshed at 72 h. Three consecutive measurement rounds were acquired per time point. Kinetic parameters were extracted using CardioExcyte 96 Control Software and each treatment condition was normalised to its corresponding DMSO vehicle control.

### hCOs culture

Culture inserts and plates were fabricated using polydimethylsiloxane (PDMS; SYLGARD 184 Silicone Elastomer, CBC Australia) prepared at a 10:1 base-to-curing agent ratio. The two components were mixed thoroughly and spun down to remove air bubbles. PDMS was then cast into machined aluminium molds (Australian National Fabrication Facility; ANFF-SA), followed by a round of vacuum degassing for 1 hour, prior to curing at 70 °C for 1 hour. Assembled culture plates were produced by bonding individual well inserts into 96-well flat-bottom tissue culture plates (Greiner and Corning) using uncured PDMS at the same ratio, with plates left to cure at 70 °C for 1 hour.

Prior to seeding at day 15 of the differentiation protocol, iPSC-derived cardiac cells were pelleted by centrifugation at 300 × g for 3 minutes and resuspended in serum-free medium consisting of MEMα GlutaMAX supplemented with 200 μM L-AA2P, 1% penicillin–streptomycin, 4% (v/v) B27 with insulin, 10 ng ml^−1^ FGF-2, and 10 ng ml^−1^ PDGF-BB (R&D Systems). Each well was seeded with 3.5 μl of a cell-matrix mixture formed of 5 × 10^4^ cardiac cells in serum-free medium, 2.6 mg ml^−1^ acid-solubilized collagen I (Devro) salt-balanced with 10× DMEM (Thermo Fisher Scientific) and pH-neutralized using 0.1 M NaOH, and 9% (v/v) Matrigel. All components were kept on ice throughout the preparation and dispensing to prevent premature gelation. Following seeding, plates were transferred to a 37 °C incubator with 5% CO_2_ for 30–50 minutes to allow gel formation. Once gelled, 150 μl of pre-warmed serum-free medium was added to each well, carefully to the side of the well, and cardiac cells were allowed to condense and self-organize into human cardiac organoids (hCOs) over 2 days.

On day 17, the media was switched to a metabolic maturation medium based on glucose-free, glutamine-free, phenol red-free DMEM (Thermo Fisher Scientific), supplemented with 1× GlutaMAX, 200 μM L-AA2P, 1% penicillin–streptomycin, 4% (v/v) B27 without insulin, 10 ng/ml FGF-2, 10 ng/ml PDGF-BB, 33 μg/ml aprotinin (Sigma or MedChemExpress), 100 μM palmitate conjugated to bovine serum albumin (Sigma), and 1 mM glucose (Sigma). Maturation medium was refreshed on day 20. On day 22, medium was changed to weaning medium, which differed from maturation medium by removal of FGF-2 and PDGF-BB, reduction of palmitate to 10 μM, increase of glucose to 5.5 mM, and addition of 1 nM recombinant human insulin (Gibco). Weaning medium was refreshed on days 24 and 27, and subsequently every 2–3 days without additional supplements. 2 μM CHIR99021 was included during the initial 2-day formation phase, and media changes on days 24 and 27 were performed with weaning medium further supplemented with 3μMDY131 (CAS: 95167-41-2; MedChemExpress) and 10 μM MK8722 (CAS: 1394371-71-1; MedChemExpress).

### Force analysis

hCOs were imaged on a Leica Thunder microscope (with LAS X software) at 37 °C with 5% CO_2_. Acquisition series were taken of each hCO at 50 Hz for 10 s using a 96-well plate set-up automatic imaging pipeline. Contraction and kinetic analysis were analysed using Tempo.ai analysis software (Dynomics). Further analyses were performed using R or Python.

### Imaging

For immunostaining, cells or hCOs were fixed in 4% paraformaldehyde (ThermoFisher Scientific; Cat #28908) and stained. hCOs were stained with primary antibodies cardiac troponin T (1:400; ab45932; Abcam) and Ki67 (1:400; ab279657; Abcam) in Blocking Buffer at 4°C for 2 h for 2D or overnight for hCOs on a rocker. hCOs were washed twice with Blocking Buffer and labelled with secondary antibodies goat anti-mouse IgG Alexa Fluor 488 (1:400; A-11001; ThermoFisher Scientific), goat anti-rabbit IgG Alexa Fluor 647 (1:400; A-21244; ThermoFisher Scientific), and DAPI (ThermoFisher Scientific; Cat #62248) at 4°C overnight on a rocker. hCOs were washed twice with Blocking Buffer, transferred to PBS, and imaged using a Zeiss LSM 900 or Yokogawa CV8000. Image analysis was performed using Fiji^49^ or CellPathFinder.

### 2D and 3D hCOs AAV6-NRG1 treatments

For 2D cardiac monolayers, D15 differentiated iPSC-derived cardiomyocytes were thawed in a warm bath at 37°C for 1min and 30 seconds. 2 × 10^6^ cells million cells were plated in precoated Matrigel P6 plates (Corning; CLS3516) in RPMI Base plus B27^+^Insulin (RPMI 1640 GlutaMAX, 48 mL, Cat# 61870-036; B27^+^Insulin supplement, 2%, 1 mL, Cat# 17504044; L-ascorbic acid 2-phosphate (AA2P), 0.1%, 50 µL, Cat# A8960-5G; GlutaMAX, 1%, 500 µL, Cat# 35050061; Penicillin/Streptomycin, 1%, 500 µL, Cat# 10378-016) and Y-27632 (ROCK inhibito; Tocris Cat #1254; 1:1000). Media was replaced with RPMI Base plus B27^+^Insulin (without ROCK inhibitor) for the following five days. At day 6, media was changed with 2D Maturation media (DMEM without glucose, phenol red, glutamine, or sodium pyruvate, 46.9 mL, Cat# A1443001; B27−Insulin conjugated with palmitic acid (B27-Insulin [Thermo Fisher Scientific Cat# A1895601], palmitic acid [Merck, Cat# P0500]) added by shaking 25 µL of 0.1 M palmitic acid per 1 mL B27−Ins at 37°C, 1,250 rpm for 2 h; final concentration 100 µM], 4%, 2 mL; AA2P, 0.1%, 50 µL, GlutaMAX, 1%, 500 µL,; Penicillin/Streptomycin, 1%, 500 µL,; D-glucose, 1 mM, 50 µL, (Sigma-Aldrich, Cat# G5767) for 1 days prior to transduction. AAV6-NRG1β were transduced at 1x 10e^5^ vectors genome per cell (1.5 x 10^11^) in 1.5 mL of 2D Maturation media. 48h later, 1.5 mL of fresh maturation media were added.

3D hCOs were transduced with AAV6-NRG1β at 1e^5^ in 150 uL of weaning media without factors for two days, and 150 µL of weaning media were added at 72h. Where indicated, the ERBB2 inhibitor TAK-165 (MedChemExpress, Cat# HY-13501; 1 µM) was added at 48 h. Measurements were performed at 24, 48, 72 and 96 h using the CardioExcyte 96 Control Software (Nanion Technologies) or Leica Thunder Microscope acquisitions and analysed with the Tempo.ai software.

### Recombinant human NRG1 treatment of hCOs

hCOs were treated with recombinant human NRG1-β1 EGF domain (rhNRG1; neuregulin-β1, STEMCELL Technologies, Cat#78071), the product and concentration used in the Cardiopedia-Ligand screen^37^. Compounds were dispensed with a Tecan D300e digital dispenser after the baseline read; DMSO was matched across all wells, including vehicle controls (≤ 0.1% final). Dose–response: one 96-well plate with vehicle or rhNRG1 at 0.01, 0.03, 0.1, 0.3, 1, 3, 10 and 30 ng/mL (n = 6 hCOs per group), read at baseline, 1 h and 24 h. rhNRG1 10 ng/mL alone, or rhNRG1 10 ng/mL with palbociclib (0.15 µM; one plate) or with isoprenaline (0.03 µM), dobutamine (1 µM) or omecamtiv mecarbil (0.1 µM; second plate), 18–20 hCOs per group. Compounds were added after the baseline read and refreshed after the 24 h read, and hCOs were read at baseline, 24 h and 48 h. Contraction was recorded and analysed as described above (Leica Thunder, Tempo.ai); only wells passing Tempo.ai quality control were analysed. For each parameter and read, each group was compared with the vehicle of its own plate by ANCOVA on log2-transformed values with the log2 baseline value as covariate (rhNRG1 alone, present on both plates, with plate as an additional covariate), with Benjamini–Hochberg correction within each read. Outliers were removed by one rule applied to every group: values outside 1.5 × the interquartile range within each plate, group and read. For the UMAP, 21 Tempo.ai parameters from every read of both combination plates were log-transformed where skewed, z-scored within plate and embedded with umap-learn (v0.5.12; 20 neighbours, minimum distance 0.3).

### 2D cardiac monolayers and cardiac organoids Phosphoproteomics

Phosphoproteomics experiments were performed with four biological replicates per group. Phosphopeptides were enriched from 16 pooled cardiac organoids or 2x10^6^ cardiac cells in 2D cardiac monolayers, yielding approximately 100 μg of total protein per sample. The high-sensitivity EasyPhos workflow was employed as previously described^17^. Briefly, pooled organoids and 2D cardiac cells were immediately quenched in ice-cold Tris-buffered saline, once the ice-cold Tris-buffered saline, 2D cardiac cells were scraped. Afterwards, they were lysed in SDC buffer (4% Sodium deoxycholate, 100 mM Tris pH 8.5) and immediately heated for 5 min at 95°C. Lysates were cooled on ice, sonicated at 30% output using 3 s on/3 s off cycles for a total sonication time of 15 seconds. Following centrifugation at 14,000 xg for 15 min at room temperature, the supernatant was transferred to clean tubes. Protein concentration was determined using a BCA assay (Thermo Fisher Scientific) with a 5 µL aliquot of each sample diluted in 20 µL of 8M urea. Samples were normalized to 50 µg of protein in a final volume of 135 µL of 4% SDC lysis buffer. Reduction and alkylation were performed by adding tris(2-carboxyethyl)phosphine (TCEP) and 2-chloroacetamide (CAA) to final concentrations of 10 mM and 40 mM, respectively, in a total volume of 15 µL. Samples were then heated at 45°C for 5 min with shaking at 1,500 rpm. Proteins (50 µg per sample) were digested overnight using a 1:100 enzyme-to-protein ratio of Trypsin/LysC (18 h at 37°C with shaking at 1,500 rpm). Phosphopeptides were subsequently enriched using the EasyPhos method. The “flow-through” peptide was retained and stored for subsequent total proteome analysis.

#### LC-MS/MS measurement

Enriched phosphopeptides in MS loading buffer (2% ACN, 0.3% TFA) were loaded onto in-house fabricated 55-cm columns with a 75-µm I.D. and packed with 1.9 µm C18 ReproSil Pur AQ particles using a Vanquish Neo HPLC coupled to an Orbitrap Astral mass spectrometer (Thermo Fisher Scientific). Column temperature was maintained at 60 °C in a Sonation column oven, and peptides separated using a binary buffer system comprising 0.1% formic acid (buffer A) and 80% ACN plus 0.1% formic (buffer B), at a flow rate of 400nl/min with a gradient of 3-19% buffer B over 20 min followed by 19-41% buffer B over 10 min, resulting in ∼30min gradients. Peptides were analyzed with one full scan (380-980 m/z, R = 240,000) at a target of 5 × 10e6 ions, followed by 300 data-independent acquisition (DIA) MS/MS scans (380-980 m/z) with HCD (target 5 x 10e4 ions, maximum injection time 3.5 ms, isolation window 2 m/z, 0 m/z window overlap, NCE 24%), with fragments detected in the Astral.

#### Phosphoproteome preprocessing

Raw data were analysed using direct DIA analysis in the Spectronaut software (version 19.3.241023.62635). A spectral library was generated against the Human UniProt FASTA database (accessed in March 2025). Default settings were used for search parameters (precursor and protein Q value cutoffs 0.01, Q value filtering, MS2 quantification). For post-translational modifications, “PTM localization” was enabled with the Phospho (STY) search option. The PTM “Probability cutoff” was set to 0 and localization filtering was performed during downstream analysis, where only class I phosphosites (localization probability > 0.75) were retained for analysis. Peptide collapse was performed within Spectronaut (with PTM consolidation “Sum”).

The following preprocessing and analyses were performed in the R software environment version 4.4.2. To remove unreliable phosphosites, we first removed all phosphosites that had a localisation probability of < 0.5, then any remaining phosphosites with a maximum localisation probability < 0.75 were further removed (retaining only class I phosphosites). We further filtered to retain phosphosites that were present in at least three samples. All values < 3 were converted to missing values as they were considered unreliable measurements indistinguishable from background noise. Phosphosite intensities were median-centred across samples to correct for systematic inter-sample differences in loadipng or acquisition efficiency. Specifically, each sample was adjusted by subtracting its column-wise median across all retained sites. To further account for changes in total protein abundance that could confound phosphorylation-level inference, host protein normalisation was applied following the method of Müller-Dott et al. (2025). For each phosphosite, the log2-transformed intensity of the corresponding host protein (derived from a matched label-free quantification proteome, requiring ≥3 valid measurements per protein across samples) was subtracted sample-by-sample. Phosphosites lacking a matched protein-level measurement were retained using their median-centred intensity without correction. This two-step normalisation separates changes in phosphorylation stoichiometry from changes in protein abundance, enabling identification of bona fide kinase-regulated signalling events.

### Kinase Activity Inference

For the iPSC-derived hCOs and human phosphoproteomics data, kinase activity was inferred using the phosphonetworks package^50^. This framework integrates multiple complementary resources to achieve broad phosphosite coverage (approximately 70% of detected sites): positional scoring from the Kinase Library^51,52^, deep learning-based kinase–substrate predictions from Phosformer, and curated kinase–substrate interactions from PhosphoSitePlus and SIGNOR. Kinase activity scores and associated P-values were computed for each contrast from the limma moderated t-statistics, using the phosphonetworks ‘combined’ network and the decoupler z-score method (≥ 5 targets per kinase); scores were used as supplied. Per-genotype per-timepoint kinase activity estimates were subsequently aggregated and visualised as volcano plots.

### Gene Ontology and Pathway Over-representation Analysis

Over-representation analysis (ORA) of significantly differentially phosphorylated genes (BH-adjusted p ≤ 0.05) was performed using clusterProfiler^53^ . The background gene set comprised all genes with ≥1 detected phosphosite. Gene Ontology Biological Process (GO BP), Molecular Function (GO MF), and Cellular Component (GO CC) terms were tested separately for all significant genes, genes with increased phosphorylation in disease (up), and genes with decreased phosphorylation in disease (down), yielding nine ORA results per comparison. KEGG and Reactome pathway enrichment was performed using clusterProfiler::enrichKEGG() and ReactomePA::enrichPathway(), respectively, against the same background. All enrichment results were BH-corrected and reported at FDR ≤ 0.05. Dotplots were generated using enrichplot with dot size proportional to gene count and colour scaled by −log10(p-value).

### Gene Set Enrichment Analysis

For gene set enrichment analysis (GSEA) on kinase activity scores, a ranked vector of phosphonetworks kinase z-scores was compiled for all kinases with ≥5 detected substrates and passed to fgsea (fast gene set enrichment analysis; Korotkevich et al.). Gene sets tested included MSigDB Hallmarks (H), KEGG (C2:CP:KEGG), and Reactome (C2:CP:REACTOME) collections, retrieved via the msigdbr package. fgsea was run with nperm = 10,000, minSize = 3, and maxSize = 500. Results were filtered at FDR ≤ 0.05, and enrichment plots were generated for all significant pathways. Normalised enrichment score (NES) was used as the primary effect-size metric on enrichment plots.

### 2D cardiac monolayers and cardiac organoids Proteomics

Approximately 8 µL of “flow-through” material, containing 1 µg of peptides, was retained following phosphopeptide enrichment for total proteome analysis. To each 8 µL peptide sample, 92 µL of water was added, followed by 100 µL of 99% ethyl acetate/1% TFA, and samples were mixed thoroughly. For peptide desalting, SDB-RPS StageTips were prepared by inserting two stacked Empore SDB-RPS disks (Sigma-Aldrich, USA) into 200 µL pipette tips, as previously described. Samples were loaded onto the SDB-RPS StageTips and centrifuged until dry. StageTips were washed with 100 µL of 99% isopropanol/1% TFA, followed by a second wash with 100 µL of 0.2% TFA/5% acetonitrile. Peptides were eluted into a 96-well plate using 5% ammonium hydroxide/25% acetonitrile and subsequently dried under vacuum at 45°C using an Eppendorf Concentrator Plus (Eppendorf, Germany). Peptides were reconstituted in 5% formic acid and stored at 4°C until LC-MS/MS analysis.

#### LC-MS/MS measurement

Peptides in MS loading buffer (2% ACN, 0.3% TFA) were loaded onto in-house fabricated 55 cm columns with a 75 µm I.D., packed with 1.9 µm C18 ReproSil Pur AQ particles using a Vanquish Neo HPLC coupled to an Orbitrap Astral mass spectrometer (Thermo Fisher Scientific). Column temperature was maintained at 60 °C in a Sonation column oven, and peptides separated using a binary buffer system comprising 0.1% formic acid (buffer A) and 80% ACN plus 0.1% formic (buffer B), at a flow rate of 400 nL/min, with a gradient of 10-35% buffer B over 50 min followed by 35-60% buffer B over 15 min, resulting in ∼65 min gradients.

Peptides were analysed with one full scan (380-980 m/z, R = 240,000) at a target of 5 × 10e6 ions, followed by 300 data-independent acquisition (DIA) MS/MS scans (380-980 m/z) with higher-energy collisional dissociation (HCD) (target 50,000 ions, maximum injection time 3.5 ms, isolation window 2 m/z, normalized collision energy 23%), with fragments detected in the Astral.

#### Proteome preprocessing

Raw data were analysed using MaxDIA (MaxQuant v2.6.7.0) in discovery DIA mode. A spectral library was generated against the Human UniProt FASTA database (accessed in March 2025) with the common contaminants and iRT standards for protein identification. Default settings were used for search parameters. The false discovery rate (FDR) for peptide-spectrum matches and protein identifications was set to 1% at peptide level. Data analysis was performed in R v4.4.2. Proteins identified as contaminants, decoy sequences, or detected in fewer than three of four samples were excluded from further analysis. Label-free quantification (LFQ) intensities were log2-transformed and normalised using a median-centring approach. For each comparison, proteins quantified in at least three samples of both groups were tested with limma. Proteins quantified in at least three samples of one group and at most one of the other were reported as present or absent.

### AAV6-NRG1β treated 2D cardiac monolayers Phosphoproteome

Phosphopeptides were enriched from 2x10^6^ cardiac cells in 2D cardiac monolayers, yielding approximately 100 μg of total protein per sample. 2D cardiac cells were immediately quenched in ice-cold Tris-buffered saline, once the ice-cold Tris-buffered saline, cells were scraped. Samples were resuspended in 85 µL of 4% SDC buffer (4% sodium deoxycholate in 100 mM Tris, pH 8.5) and boiled at 95°C for 5 min with shaking at 1,500 rpm. The samples were then cooled to room temperature and sonicated at 30% output using 3 s on/3 s off cycles for a total sonication time of 15 seconds. Following centrifugation at 14,000 xg for 15 min at room temperature, the supernatant was transferred to clean tubes. Protein concentration was determined using a BCA assay with a 5 µL aliquot of each sample diluted in 20 µL of 8M urea. Samples were normalized to 50 µg of protein in a final volume of 135 µL of 4% SDC lysis buffer. Reduction and alkylation were performed by adding tris(2-carboxyethyl)phosphine (TCEP) and 2-chloroacetamide (CAA) to final concentrations of 10 mM and 40 mM, respectively, in a total volume of 15 µL. Samples were then heated at 45°C for 5 min with shaking at 1,500 rpm. Proteins (50 µg per sample) were digested overnight using a 1:100 enzyme-to-protein ratio of Trypsin/LysC (18 h at 37°C with shaking at 1,500 rpm). Phosphopeptides were subsequently enriched using the EasyPhos method. The “flow-through” peptide was retained and stored for subsequent total proteome analysis.

#### LC-MS/MS measurement

Enriched phosphopeptides in MS loading buffer (2% ACN, 0.3% TFA) were loaded onto in-house fabricated 55-cm columns with a 75-µm I.D. and packed with 1.9 µm C18 ReproSil Pur AQ particles using a Vanquish Neo HPLC coupled to an Orbitrap Astral mass spectrometer (Thermo Fisher Scientific). Column temperature was maintained at 60 °C in a Sonation column oven, and peptides separated using a binary buffer system comprising 0.1% formic acid (buffer A) and 80% ACN plus 0.1% formic (buffer B), at a flow rate of 400nl/min with a gradient of 3-19% buffer B over 20 min followed by 19-41% buffer B over 10 min, resulting in ∼30min gradients. Peptides were analyzed with one full scan (380-980 m/z, R = 240,000) at a target of 5 × 10e6 ions, followed by 300 data-independent acquisition (DIA) MS/MS scans (380-980 m/z) with HCD (target 5 x 10e4 ions, maximum injection time 3.5 ms, isolation window 2 m/z, 0 m/z window overlap, NCE 24%), with fragments detected in the Astral.

#### Phosphoproteome preprocessing

Raw data were analysed using direct DIA analysis in the Spectronaut software (version 19.3.241023.62635). A spectral library was generated against the Human UniProt FASTA database (accessed in March 2025). Default settings were used for search parameters (precursor and protein Q value cutoffs 0.01, Q value filtering, MS2 quantification). For post-translational modifications, “PTM localization” was enabled with the Phospho (STY) search option. The PTM “Probability cutoff” was set to 0 and localization filtering was performed during downstream analysis, where only class I phosphosites (localization probability > 0.75) were retained for analysis. Peptide collapse was performed within Spectronaut (with PTM consolidation “Sum”).

The following preprocessing and analyses were performed in the R software environment version 4.4.2. To remove unreliable phosphosites, we first removed all phosphosites that had a localisation probability of < 0.5, then any remaining phosphosites with a maximum localisation probability < 0.75 were further removed (retaining only class I phosphosites). Intensities were log2-transformed and normalised to the host protein: the log2 intensity of the matched protein (proteins quantified in ≥ 6 samples) was subtracted sample by sample, and phosphosites without a matched protein were left uncorrected. For each timepoint, phosphosites quantified in at least two of three samples in either condition were retained, samples were median-centred, and NRG1β was compared with empty vector using limma, without imputation.

### AAV6-NRG1β treated 2D cardiac monolayers Proteome

#### Sample preparation

Approximately 8 µL of “flow-through” material, containing 1 µg of peptides, was retained following phosphopeptide enrichment for total proteome analysis. To each 8 µL peptide sample, 92 µL of water was added, followed by 100 µL of 99% ethyl acetate/1% TFA, and samples were mixed thoroughly. For peptide desalting, SDB-RPS StageTips were prepared by inserting two stacked Empore SDB-RPS disks (Sigma-Aldrich, USA) into 200 µL pipette tips, as previously described. Samples were loaded onto the SDB-RPS StageTips and centrifuged until dry.

StageTips were washed with 100 µL of 99% isopropanol/1% TFA, followed by a second wash with 100 µL of 0.2% TFA/5% acetonitrile. Peptides were eluted into a 96-well plate using 5% ammonium hydroxide/25% acetonitrile and subsequently dried under vacuum at 45°C using an Eppendorf Concentrator Plus (Eppendorf, Germany). Peptides were reconstituted in 5% formic acid and stored at 4°C until LC-MS/MS analysis.

#### LC-MS/MS measurement

Peptides in MS loading buffer (2% ACN, 0.3% TFA) were loaded onto in-house fabricated 55 cm columns with a 75 µm I.D., packed with 1.9 µm C18 ReproSil Pur AQ particles using a Vanquish Neo HPLC coupled to an Orbitrap Astral mass spectrometer (Thermo Fisher Scientific). Column temperature was maintained at 60 °C in a Sonation column oven, and peptides separated using a binary buffer system comprising 0.1% formic acid (buffer A) and 80% ACN plus 0.1% formic (buffer B), at a flow rate of 400 nL/min, with gradient of 10-35% buffer B over 50 min followed by 35-60% buffer B over 15 min, resulting in ∼65 min gradients.

Peptides were analyzed with one full scan (380-980 m/z, R = 240,000) at a target of 5 × 10e6 ions, followed by 300 data-independent acquisition (DIA) MS/MS scans (380-980 m/z) with higher-energy collisional dissociation (HCD) (target 50,000 ions, maximum injection time 3.5 ms, isolation window 2 m/z, normalized collision energy 23%), with fragments detected in the Astral.

#### Proteome preprocessing

Raw data were analysed using MaxDIA (MaxQuant v2.6.7.0) in discovery DIA mode. A spectral library was generated against the Human UniProt FASTA database (accessed in March 2025) with the common contaminants and iRT standards for protein identification. Default settings were used for search parameters. The false discovery rate (FDR) for peptide-spectrum matches and protein identifications was set to 1% at peptide level. Data analysis was performed in R v4.4.2. Proteins identified as contaminants, decoy sequences, or detected in fewer than three of four samples were excluded from further analysis. Label-free quantification (LFQ) intensities were log2-transformed and normalised using a median-centreing approach.

### Human cohort Phosphoproteome Sample Preparation

Snap-frozen, powdered cardiac tissues (12-87 mg wet weight) were resuspended in 180 µL of 4% SDC buffer (4% sodium deoxycholate in 100 mM Tris, pH 8.5) and heated at 95°C for 5 min with shaking at 1,500 rpm. Samples were cooled to room temperature, briefly centrifuged, and sonicated at 30% output (3 s on/3 s off) for a total of 15 seconds. Following centrifugation at 14,000 xg for 15 min at room temperature, the supernatant was transferred to clean tubes. A BCA assay was performed to determine the protein concentration. Samples were then diluted with 4% SDC lysis buffer to a final volume of 180 µL. Reduction and alkylation were performed by adding 20 µL of tris(2-carboxyethyl)phosphine (TCEP) and 2-chloroacetamide (CAA) to final concentrations of 10 mM and 40 mM, respectively, followed by heating at 45°C for 5 min with shaking at 1,500 rpm. Samples were subsequently incubated at room temperature for 40 minutes. Protein was precipitated by sequential addition of 800 µL methanol, 200 µL chloroform, and 600 µL water, with mixing between each addition. Following centrifugation at 3,000 xg for 5 min at room temperature, the upper 80% of the supernatant was removed and discarded. To pellet the protein, 600 µL methanol was added, and samples were centrifuged at 3,000 xg for 5 min at room temperature. Pellets were briefly air-dried by inversion, and the protein was resuspended in 200 µL of 4% SDC buffer, with sonication. 10 µL of NaCl solution and 840 µL of pre-chilled acetone (-30°C) were added to each sample and mixed thoroughly. All tubes were incubated overnight at -30°C. The following day, samples were centrifuged at 20,000 xg for 15 min at 4°C, and the supernatants were discarded. Protein pellets were air-dried and resuspended in 155 µL of 4% SDC buffer, followed by sonication (30% output, 3 s on/3 s off, 15 s total).

A BCA assay was performed to determine the protein concentration using a 5 µL aliquot of each sample diluted with 20 µL of 8M urea. All samples were normalized to a final amount of 150 µg of protein in 150 µL of 4% sodium deoxycholate (SDC) lysis buffer. A total of 150 µg of protein per sample was digested overnight using a 1:50 enzyme-to-protein ratio of Trypsin/LysC (18 h at 37°C with shaking at 1,500 rpm). Phosphopeptides were subsequently enriched using the EasyPhos method. The “flow-through” peptides were retained and stored for subsequent proteome analysis.

#### LC-MS/MS measurement

Enriched phosphopeptides in MS loading buffer (2% ACN, 0.3% TFA) were loaded onto in-house fabricated 55-cm columns with a 75-µm I.D. and packed with 1.9 µm C18 ReproSil Pur AQ particles using a Vanquish Neo HPLC coupled to an Orbitrap Astral mass spectrometer (Thermo Fisher Scientific). Column temperature was maintained at 60 °C in a Sonation column oven, and peptides separated using a binary buffer system comprising 0.1% formic acid (buffer A) and 80% ACN plus 0.1% formic (buffer B), at a flow rate of 400nl/min with a gradient of 3-19% buffer B over 20 min followed by 19-41% buffer B over 10 min, resulting in ∼30min gradients. Peptides were analyzed with one full scan (380-980 m/z, R = 240,000) at a target of 5 × 10e6 ions, followed by 300 data-independent acquisition (DIA) MS/MS scans (380-980 m/z) with HCD (target 5 x 10e4 ions, maximum injection time 3.5 ms, isolation window 2 m/z, 0 m/z window overlap, NCE 24%), with fragments detected in the Astral.

#### Phosphoproteome preprocessing

Raw data were analysed using direct DIA analysis in the Spectronaut software (version 19.1.240724.62635). A spectral library was generated against the Human UniProt FASTA database (accessed in January 2024). Default settings were used for search parameters (precursor and protein Q value cutoffs 0.01, Q value filtering, MS2 quantification). For post-translational modifications, “PTM localization” was enabled with the Phospho (STY) search option. The PTM “Probability cutoff” was set to 0.75 ensuring only class I phosphosites were retained for analysis. Peptide collapse was performed within Spectronaut (with PTM consolidation “Sum”).

The following preprocessing and analyses were performed in the R software environment version 4.4.2. The differential analysis compared 22 pDCM samples taken at VAD implantation (28 VAD samples minus 5 with myocarditis-associated disease and one excluded as a technical outlier) with 14 donor hearts. Phosphosites present in at least 3 of the 36 samples were retained (44,794 phosphosites). Missing values were imputed with half the row minimum on the linear scale, intensities were log2-transformed, the matched host-protein log2 intensity was subtracted sample by sample (phosphosites without a matched protein were left uncorrected) and samples were median-centred. Differential phosphorylation was tested with limma (empirical Bayes with intensity trend and robust variance), with Benjamini–Hochberg correction.

#### Functional annotation of phosphosites

Regulated phosphosites (human, adj. P < 0.05 and |log_2_FC| > 1, 2,187 sites; iPSC models, the same thresholds in any of 11 contrasts, 7,599 sites; NRG1β, P < 0.05 and |log_2_FC| > 1 at any timepoint, 5,897 sites) were annotated against PhosphoSitePlus regulatory sites^54^ and the Ochoa functional score and assigned to five levels^55^ : L1, function known; L2, studied without a single-site function; L3a/L3b, observed only in large-scale mass spectrometry (Ochoa score ≥ or < 0.5); L4, recorded but unscored; L5, not previously recorded. Literature for sites without a PhosphoSitePlus function was curated by large language model agents (Claude, Anthropic) using only gene names and residues; every cited PubMed record was checked without AI, and positive claims were audited by independent verifier agents. The authors checked curation-added L1 sites against the original publications. To test robustness, kinase activity inference was repeated using only sites with an Ochoa score ≥ 0.5 (Extended Data Figs. 2, 7 and 10).

### Cell-type composition of the proteome

Each quantified protein was assigned to a cardiac cell type using the paediatric heart single-nucleus RNA-seq cohort. Raw CellBender pseudobulk counts of the 13 control hearts were converted to counts per million and averaged per cell type (cardiomyocyte, fibroblast, endothelial, pericyte, smooth muscle, immune, neuronal); a gene was considered cell-type-specific when its mean expression in one cell type exceeded 2.5 times that of the second-highest cell type^56^. Proteins annotated as secreted to blood in the Human Protein Atlas (785 genes) were excluded as plasma contaminants. For each heart, the summed intensities of the cell-type-specific proteins detected in it were expressed as a percentage per cell type; group means were compared with two-sided Mann–Whitney tests. These values describe the share of protein signal, not cell number. The same procedure was applied to the phosphoproteome using the raw phosphosite intensities (before host-protein normalisation), each site assigned to the cell type of its protein.

## Data availability

The mass spectrometry proteomics and phosphoproteomics data have been deposited to the ProteomeXchange Consortium via the PRIDE partner repository with the following identifiers: PXD087265 (human cohort), and PXD088065 for iPSC-cardiac models. The public adult heart-failure datasets re-analysed in this study are available under PXD016761^19^, PXD012664^11^, PXD068439^18^ and PXD068672/PXD068397^20^. Single-nucleus RNA-sequencing data used for cell-type assignment and for fine-tuning the transfer-learning model are available in the Gene Expression Omnibus under accession GSE352615.

## Code availability

Code used to analyse the data and generate the figures is available at https://github.com/marcsmelon/pdcm-phosphoproteomics

## Acknowledgements

We thank the patients and families who donated valuable samples to the Melbourne Childrenʼs Heart Tissue Bank (supported by Royal Childrenʼs Hospital Foundation). We acknowledge the support and technical assistance of the MCRI iPSC derivation and gene editing core facility and Stafford Fox Drug Discovery Facility. These facilities were established by a generous donation from the Stafford Fox Medical Research Foundation and are currently supported by Phenomics Australia (National Collaborative Research Infrastructure Strategy (NCRIS) program) and the Novo Nordisk Foundation Center for Stem Cell Medicine (reNEW) (Grant Number: NNF21CC0073729). This research used the Australian Research Data Commons (ARDC) Nectar Research Cloud for compute (NCRIS).

## Author contributions

M.S.-M., K.I.W., D.A.E. and E.R.P. conceived and designed the study. M.S.-M., V.I., Y.M., L.H. H. L., H.H., S.J.H. collected, analysed and interpreted mass spectrometry data. M.S.-M, H.L.P., Y.M., and A.H. performed cell culture and drug-screening experiments. M.S.-M analysed the human and iPSC proteomics and phosphoproteomics data and performed and analysed iPSC-based functional assays. B.Q., W.G.T. and M.E.R. designed and provided reagents for viral transduction experiments and contributed to the design of the overexpression experiments. V.I., A.T.P., I.K., I.E.K., J.M., R.G.W., C.C.S.-D., A.B. and J.I. consented patients, provided samples and interpreted clinical data. N.R.M, P.V. F.J.R and M.R. analysed and interpreted single nuclei RNA-seq data. N.R.M and C.V.T trained and interpreted the Geneformer data. M.S.-M. prepared figures and wrote the manuscript. D.A.E. and E.R.P. edited and reviewed the manuscript. All authors reviewed and approved the final manuscript. D.A.E and E.R.P supervised the work and acquired funding.

---

**Extended Data Fig. 1.**
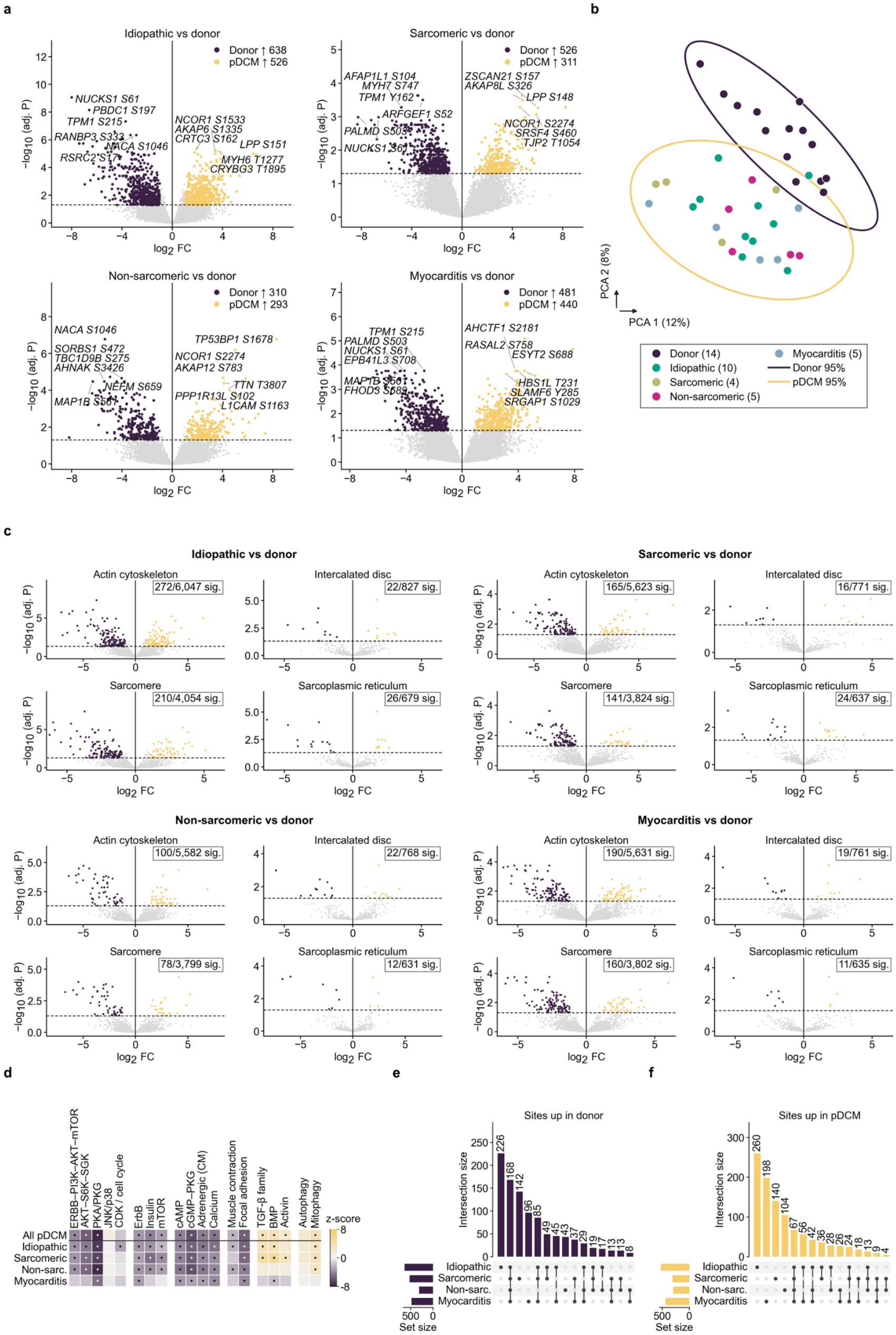
Phosphoproteomic remodelling and convergence across diverse pDCM aetiologies. **a**, Volcano plots of phosphosites for each pDCM aetiology versus pooled donor controls (left to right: idiopathic, sarcomeric, non-sarcomeric, myocarditis). Gold, enriched in pDCM; purple, enriched in Donors (adj. P < 0.05, |log_2_FC| > 1). **b**, Principal component analysis of 40 hearts (14 donor, 26 pDCM; DCM 4 excluded as a technical outlier, as in the aetiology comparisons), using 43,756 phosphosites quantified in all samples after the same preprocessing as the differential analysis. Points are coloured by aetiology; ellipses, 95% normal-theory ellipses for donor and pDCM hearts. **c**, GO cellular-component volcano plots for each aetiology across four cardiac compartments (actin cytoskeleton, intercalated disc, sarcomere, sarcoplasmic reticulum); boxes give significant/measured sites per compartment. **d**, Kinase-pathway activity across all pDCM hearts (22 versus 14 donors) and each aetiology. Kinase activity was inferred as a z-score from the phosphosite changes of each kinase’s substrates (phosphonetworks). **e, f**, UpSet plots of phosphosites enriched in donors (**e**; log_2_FC < −1, adj. P < 0.05) and in pDCM (**f**; log_2_FC > 1, adj. P < 0.05) across the four aetiologies. Bars, number of sites in each exclusive intersection; left bars, total significant sites per aetiology. Each pDCM aetiology was compared with the pooled donor hearts (n = 14): idiopathic (n = 10), sarcomeric (n = 4), non-sarcomeric (n = 5) and myocarditis (n = 5). The two hearts with Barth syndrome were not assigned to an aetiology group. Gold, enriched in pDCM; purple, enriched in donors; grey, non-significant (adj. P < 0.05, |log_2_FC| > 1).

**Extended Data Fig. 2.**
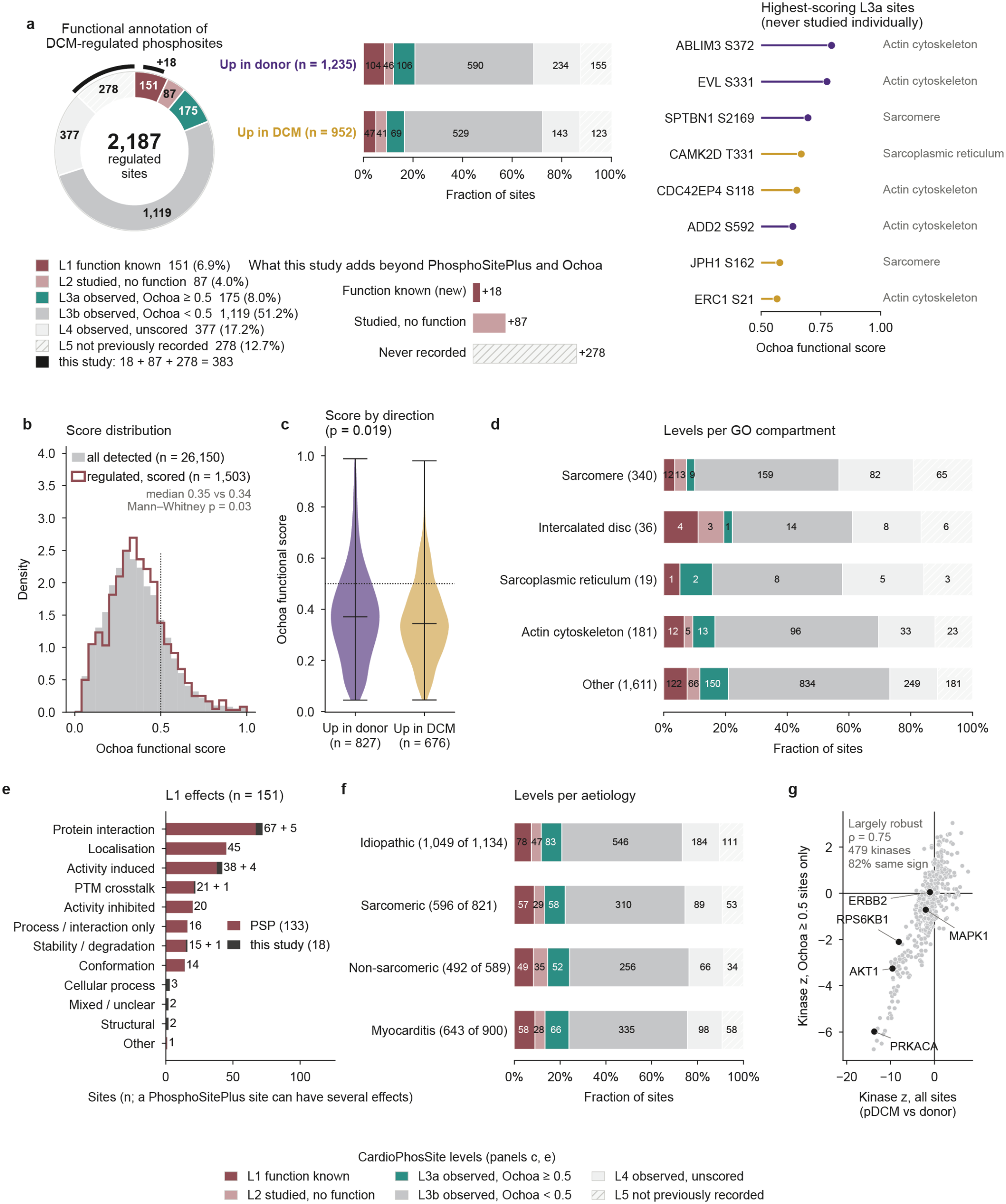
Functional annotation of regulated phosphosites in human pDCM myocardium. Human myocardium, pDCM versus donor; significant sites as in Fig. 1 (adj. P < 0.05, |log_2_FC| > 1; 2,187 unique sites). L1, function known (PhosphoSitePlus regulatory site, or a single-site function in the literature); L2, studied without a single-site function; L3a and L3b, observed only in large-scale mass spectrometry, Ochoa functional score ≥ 0.5 or < 0.5; L4, recorded but without an Ochoa score; L5, not previously recorded in PhosphoSitePlus, UniProt, PubMed or the Ochoa atlas. **a**, Left, levels of all regulated sites; the outer ring marks annotation contributed by this study (18 L1 sites from literature curation, 87 L2 and 278 L5 sites; 383 in total). Barplot levels by direction (up in donor, n = 1,235; up in pDCM, n = 952; χ^2^ test of direction × level, P = 0.00045) and the sites added beyond PhosphoSitePlus and Ochoa (function known, 18, of which 7 are missed by both resources; studied without function, 87; never recorded, 278, of which 228 also pass the localisation and shared-peptide checks and 33 are detected in public heart phosphoproteomes). Right, highest-scoring L3a sites (Ochoa score ≥ 0.5, never studied individually. **b**, Ochoa functional score of all detected sites (n = 26,150) and of regulated sites with a score (n = 1,503); median 0.35 versus 0.34, Mann–Whitney P = 0.03. **c**, Ochoa score by direction (up in donor, n = 827; up in pDCM, n = 676; Mann–Whitney P = 0.019); dotted line indicating 0.5. **d**, Levels per GO cellular compartment (sarcomere, intercalated disc, sarcoplasmic reticulum, actin cytoskeleton, and other). **e**, Regulatory effects of the 151 L1 sites: PhosphoSitePlus annotations (133 sites) and effects of the 18 sites added by literature curation (black). **f**, Levels per aetiology (each aetiology versus donor, same thresholds); only sites with a level are counted. **g**, Kinase activity inferred from all sites versus from sites with Ochoa score ≥ 0.5 only (phosphonetworks combined network, z-score; 479 kinases; Spearman ρ = 0.75, 82% same sign).

**Extended Data Fig. 3.**
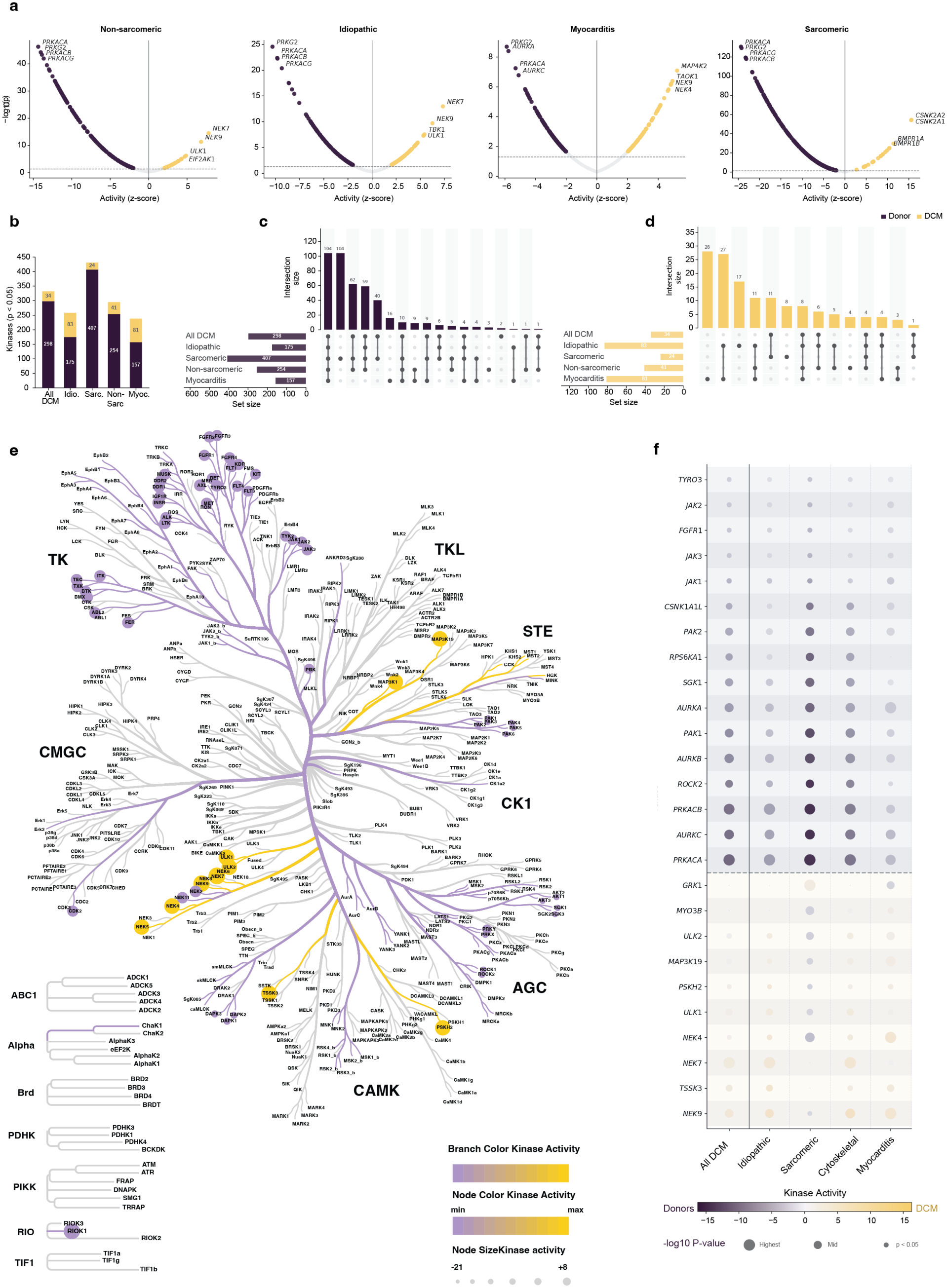
Aetiology-resolved kinase activity inference across the human pDCM cohort. **a**, Kinase activity inference volcano plots for each pDCM aetiology versus pooled donor controls (Non-sarcomeric, Idiopathic, Myocarditis, Sarcomeric). x-axis, kinase activity z-score (phosphonetworks); y-axis, −log_10_(p-value); purple, donor-active; gold, pDCM-active. Top kinases are labelled. **b**, Counts of significantly active kinases (p < 0.05; |Kinase activity| > 1.5) per comparison, split by direction (gold, pDCM; purple, donor), with set sizes shown. **c**, UpSet plot of donor-active kinases across the pooled (All-DCM) and four aetiology-specific comparisons, showing intersection sizes. **d**, UpSet plot of pDCM-active kinases across the same comparisons. **e**, CORAL Kinome tree of commonly inferred kinase activity for the pooled and four aetiology-specific comparisons. Branch and node colour encode kinase activity (purple, active in donor; gold, active in pDCM); node size encodes activity magnitude. Kinase families are labelled (TK, TKL, STE, CK1, AGC, CAMK, CMGC and others). **f**, Dot plot of selected kinase activities across the pooled and four aetiology-specific comparisons. Dot colour encodes kinase activity (purple, active in non-diseased; gold, active in pDCM); dot size encodes −log_10_(p-value) within each comparison. Kinases above the dashed line are donor-active; those below are pDCM-active.

**Extended Data Fig. 4.**
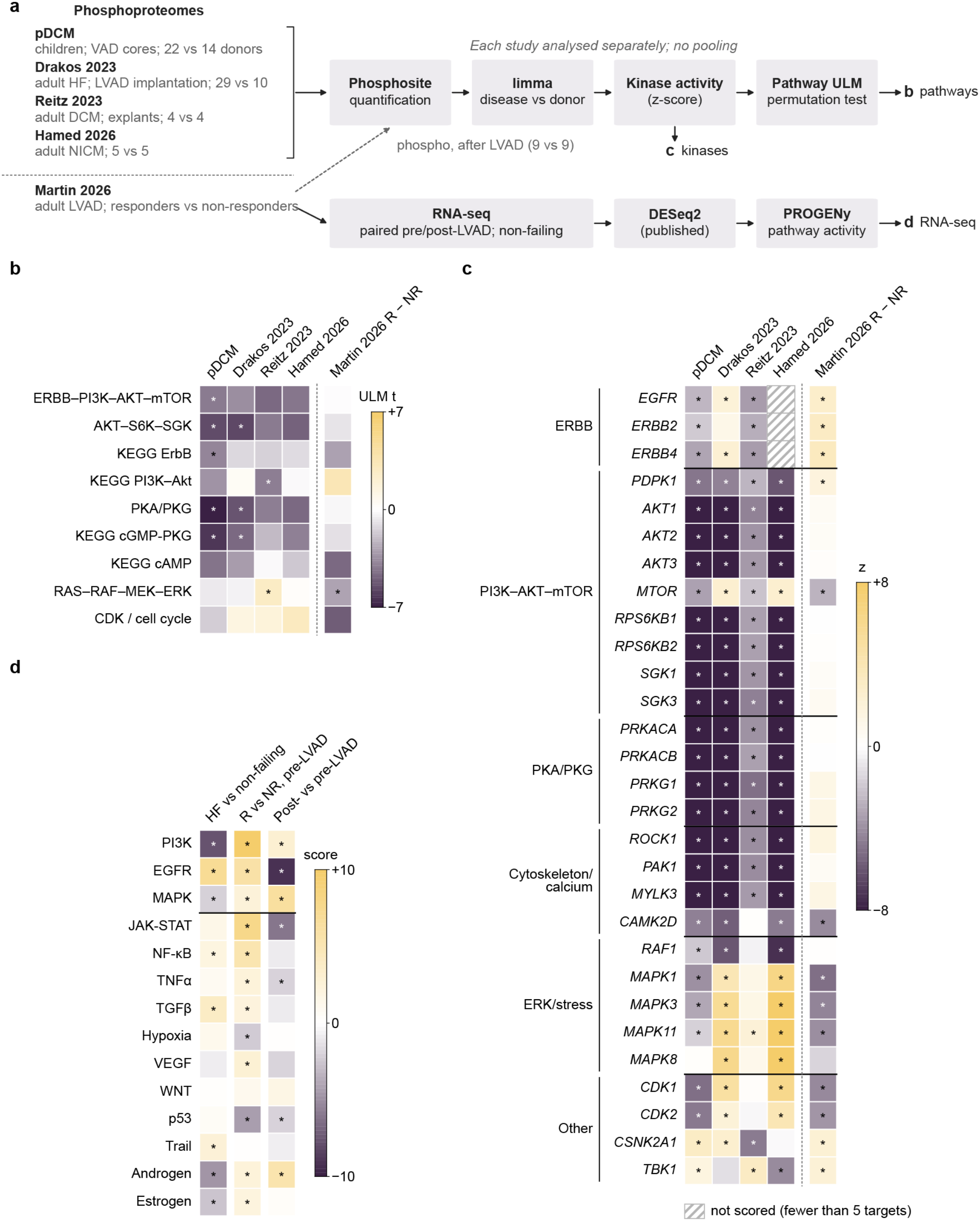
Kinase-pathway and kinase activity in adult heart failure compared with pDCM. **a**, Workflow: public adult heart-failure phosphoproteomes were each reanalysed with the pDCM pipeline (phosphosite quantification, limma, kinase activity, kinase-pathway analysis; no data pooled). **b**, Kinase-pathway enrichment (z-score). **c**, Activity of 31 key kinases grouped along the signalling cascade (z-score; * P < 0.05). **d**, Bulk RNA-seq paired pre-LVAD and post-LVAD explants with 10 responders (R) and 9 non-responders. PROGENy pathway activity (* P < 0.05). Purple enriched in non-disease, gold enriched in DCM.

**Extended Data Fig. 5.**
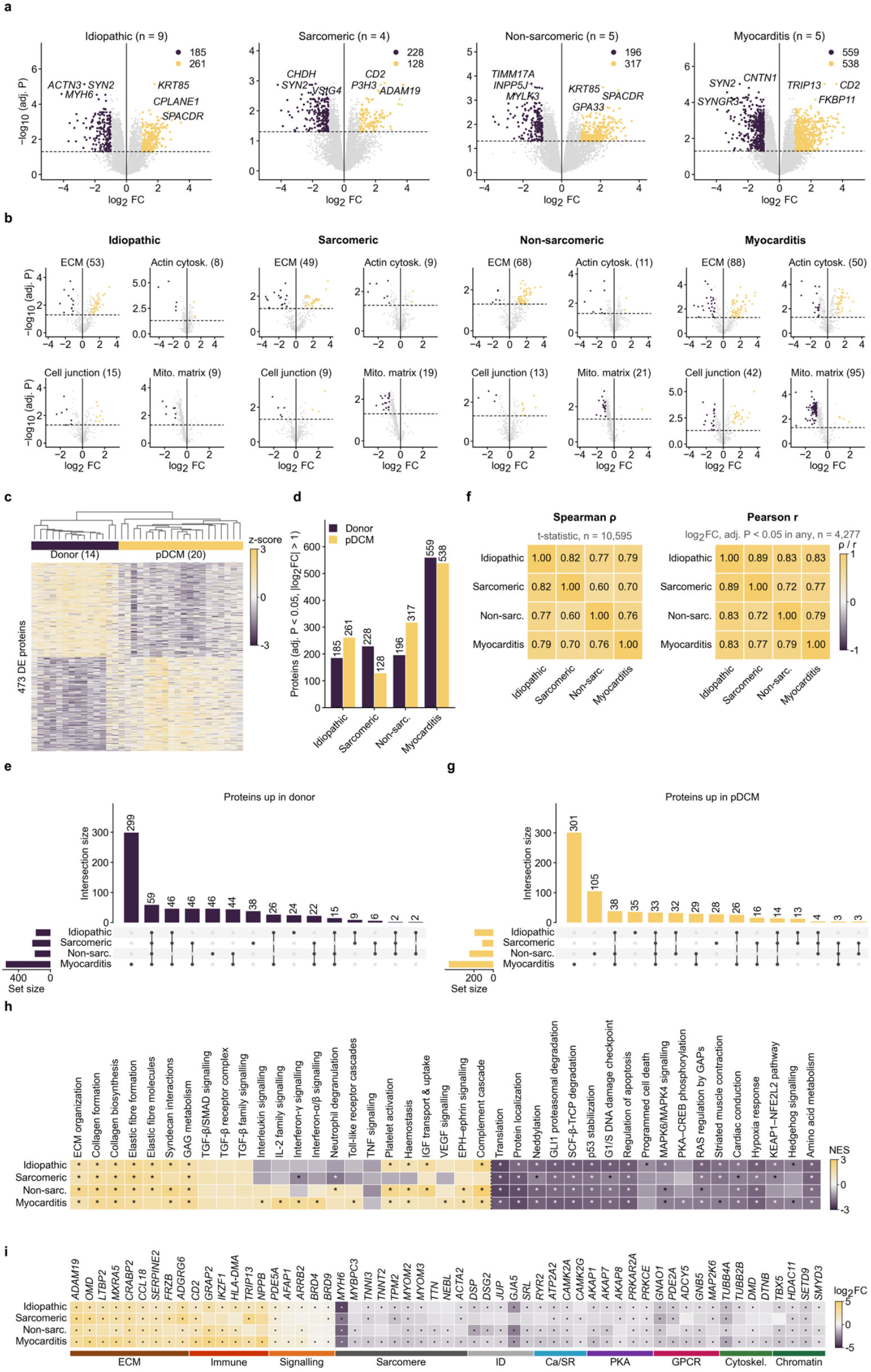
Proteomic remodelling and convergence across diverse aetiologies in pDCM. **a**, Volcano plots of proteins for each aetiology versus donors; dashed line, adj. P = 0.05. Numbers of significant proteins are given in the key; the three most significant proteins on each side are labelled. **b**, GO cellular-component volcano plots for each aetiology across four compartments: extracellular matrix, actin cytoskeleton, cell-cell junction, and mitochondrial matrix; significant-protein counts annotated per compartment. **c**, Heatmap of the 473 proteins differentially expressed in the pooled pDCM comparison (20 pDCM hearts, excluding myocarditis, versus 14 donors; one row per gene). Colour, z-scored intensity; rows ordered by log_2_FC; columns, individual hearts. **d**, Protein counts per aetiology, split by direction (purple, donor; gold, pDCM). **e, g**, UpSet plots of proteins enriched in donors (**e**; log_2_FC < −1, adj. P < 0.05) and in pDCM (**g**; log_2_FC > 1, adj. P < 0.05) across the four aetiologies. Bars, number of proteins in each exclusive intersection; left bars, total per aetiology. **f**, Correlation between aetiologies: Spearman correlation of protein t-statistics across the 10,595 proteins quantified in all four comparisons (left), and Pearson correlation of log_2_FC across the 4,277 proteins significant (adj. P < 0.05) in at least one aetiology (right). **h**, Reactome pathway enrichment heatmap across the four aetiologies. Rows, aetiologies; columns, pathways ordered from donor-enriched (purple) to pDCM-enriched (gold); colour encodes NES; asterisks mark p < 0.05. **i**, log_2_FC of selected marker proteins grouped by functional category. Dot indicates significance (adj. P < 0.05; gold, upregulated in pDCM; purple, downregulated in pDCM).

**Extended Data Fig. 6.**
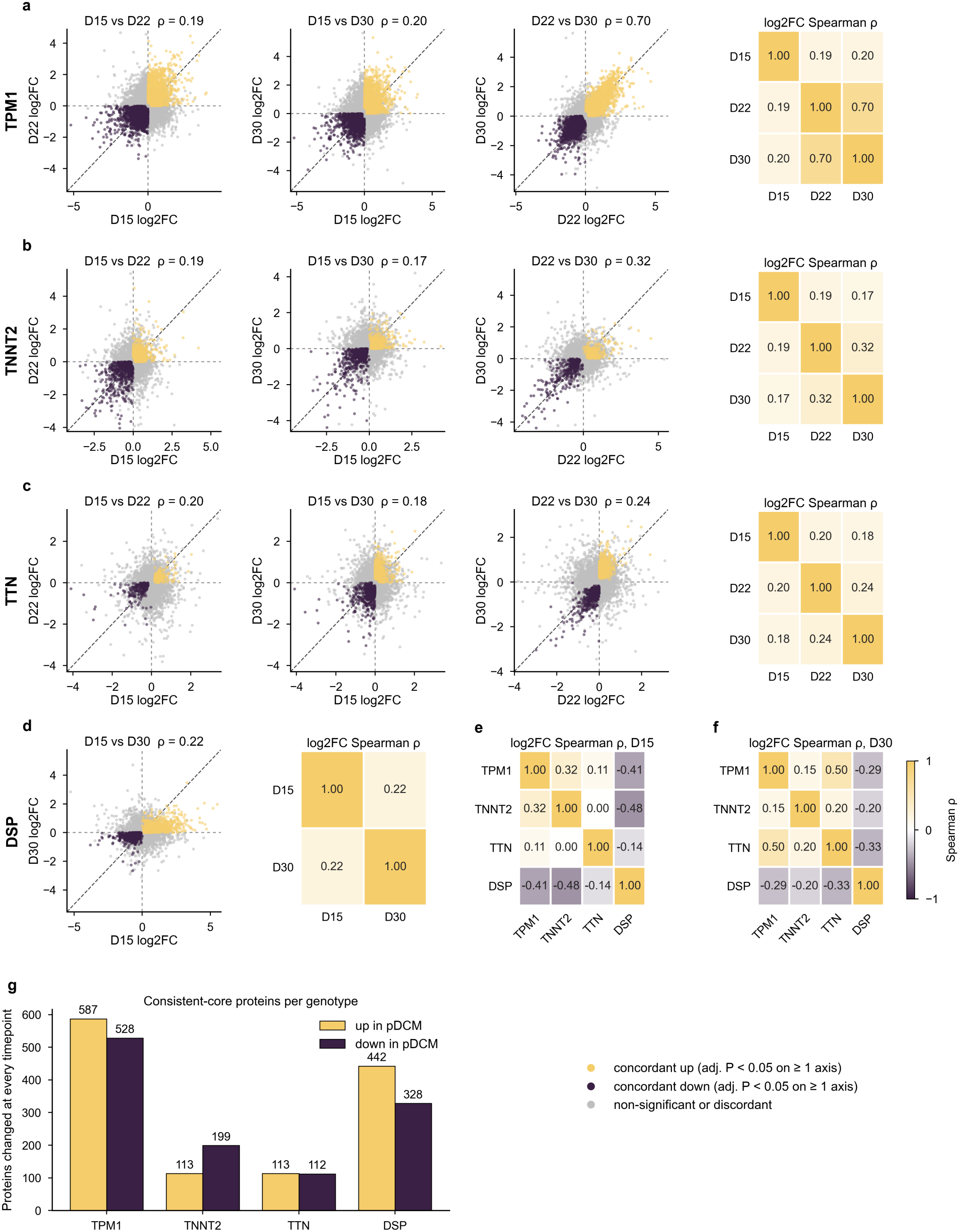
Cross-genotype comparison of the iPSC-cardiac proteome. **a–d**, Pairwise comparison of protein log_2_ fold-changes (pDCM versus isogenic control) between differentiation timepoints within each genotype: TPM1 (**a**), TNNT2 (**b**), TTN (**c**) and DSP (**d**; D15 and D30 only), with the corresponding Spearman ρ matrix; only proteins quantified at all timepoints of a genotype are included (8,740–8,937). Gold, higher in pDCM at both timepoints; purple, lower in pDCM at both timepoints (adj. P < 0.05); grey, discordant. **e, f**, Spearman ρ of protein log_2_FC between the four genotypes at D15 (**e**) and D30 (**f**). **g**, Proteins changed in the same direction at every profiled timepoint of each genotype (nominal P < 0.05 at each timepoint); gold, up in pDCM; purple, down in pDCM.

**Extended Data Fig. 7.**
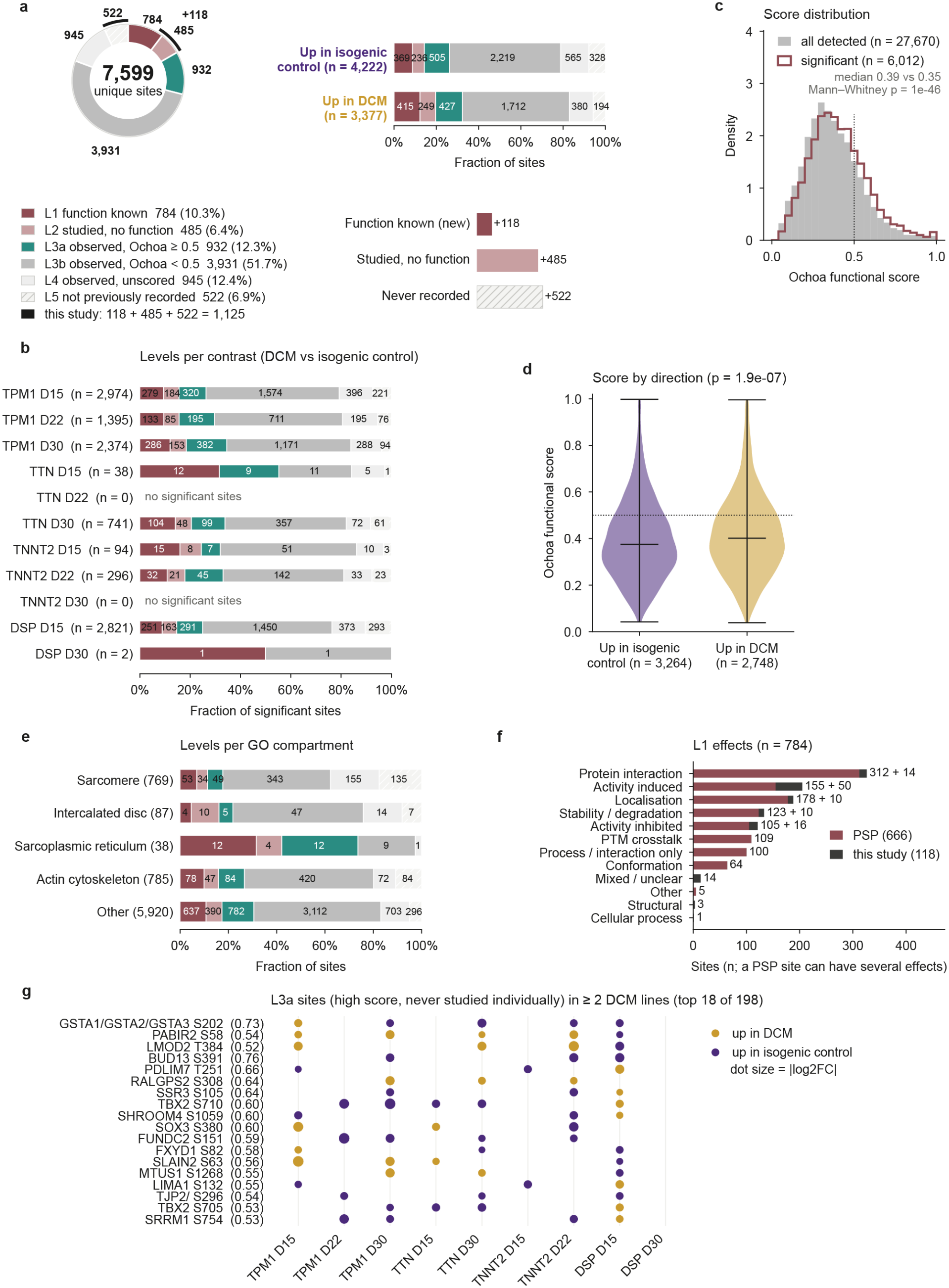
Functional annotation of regulated phosphosites in pDCM iPSC-cardiac models. **a**, Left, levels of the 7,599 unique sites significant, (centre) levels by direction up in isogenic control (n = 4,222; purple) and up in DCM (n = 3,377; gold); χ^2^ test of direction × level, P = 4.8 × 10^−10^. Bottom, sites added beyond PhosphoSitePlus and Ochoa: function known, 118 (50 missed by both resources); studied without function, 485; never recorded, 522 (368 pass all checks). **b**, Levels per contrast (n = significant sites): TPM1 D15 (2,974), D22 (1,395), D30 (2,374); TTN D15 (38), D22 (0), D30 (741); TNNT2 D15 (94), D22 (296), D30 (0); DSP D15 (2,821), D30 (2). **c**, Ochoa score of significant sites with a score (n = 6,012; outline) and of all detected sites with a score (n = 27,670; grey); medians 0.39 and 0.35; Dotted line, 0.5. **d**, Ochoa score of significant sites by direction: up in isogenic control (n = 3,264) and up in DCM (n = 2,748); centre line, median; whiskers, range. Dotted line, 0.5. **e**, GO cellular compartment including sarcomere (n = 769), intercalated disc (87), sarcoplasmic reticulum (38), actin cytoskeleton (785) and other (5,920). **f**, Regulatory effects of the 784 L1 sites. **g**, L3a sites significant in at least two DCM lines (genotypes): the 18 of 198 with the most lines, then the highest Ochoa score (in brackets). Dot colour, direction (gold, up in DCM; purple, up in isogenic control); dot size, |log_2_FC|. Columns, contrasts with at least one significant site.

**Extended Data Fig. 8.**
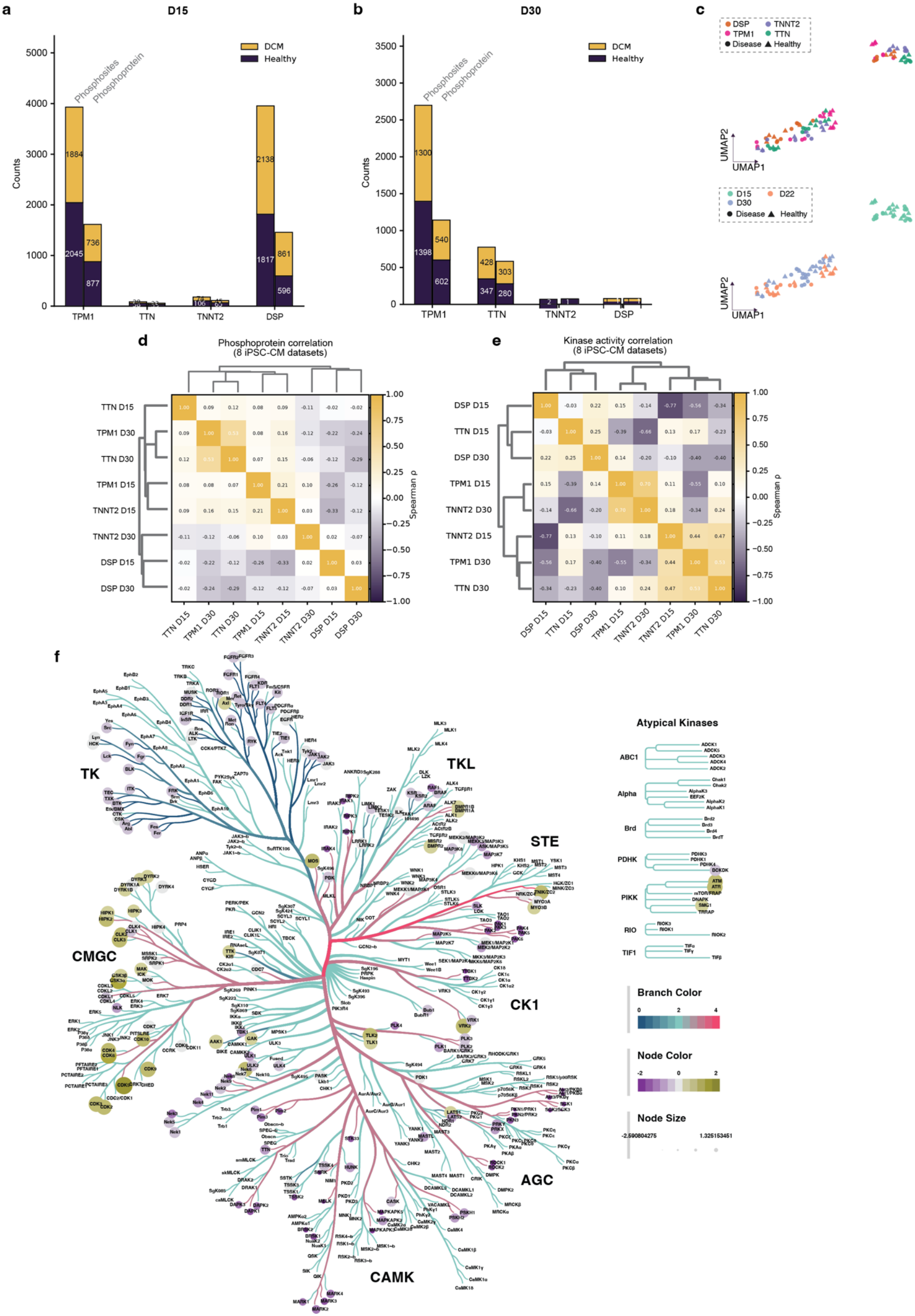
Convergent phosphoproteomic remodelling and kinome-wide activity correlation across pDCM iPSC-cardiomyocyte genotypes. a-b, Total phosphosite and phosphoprotein counts significantly expressed (adj. P < 0.05, |log_2_FC| > 1) between pDCM and isogenic-control iPSC-cardiomyocytes for each genotype (TPM1, TTN, TNNT2, DSP) at D15 (a) and D30 (b). For each genotype, the left bar shows phosphosite counts and the right bar shows phosphoprotein counts (gold, enriched in pDCM; purple, enriched in isogenic controls; values are counts within each segment). c, UMAP embedding of phosphoproteomic profiles from all iPSC-cardiomyocyte samples, coloured by genotype (top; DSP, orange; TPM1, pink; TNNT2, purple; TTN, teal) and by differentiation timepoint (bottom; D15, teal; D22, orange; D30, blue); point shape denotes condition (circle, Disease; triangle, non-diseased. d, hierarchically clustered heatmap of pairwise Spearman correlations in phosphoprotein-level signal across the eight iPSC-CM genotype–timepoint datasets (D15 and 30), colour and inset values show Spearman’s ρ. e, As in d, for kinase activity scores across the same eight datasets. f, CORAL-plot representation of the human kinome integrating activity across the four pDCM iPSC-CM genotypes (TPM1, TTN, TNNT2, DSP). Node colour encodes mean kinase activity averaged across genotypes in which the kinase was detected (gold, active in pDCM; purple, active in isogenic controls); node size encodes the magnitude of mean kinase activity; branch colour encodes the number of genotypes sharing inferred kinase expression (0–4) in which each kinase was detected. Kinase family branches are labelled (TK, TKL, STE, CK1, CMGC, AGC, CAMK, and atypical kinases, right panel).

**Extended Data Fig. 9.**
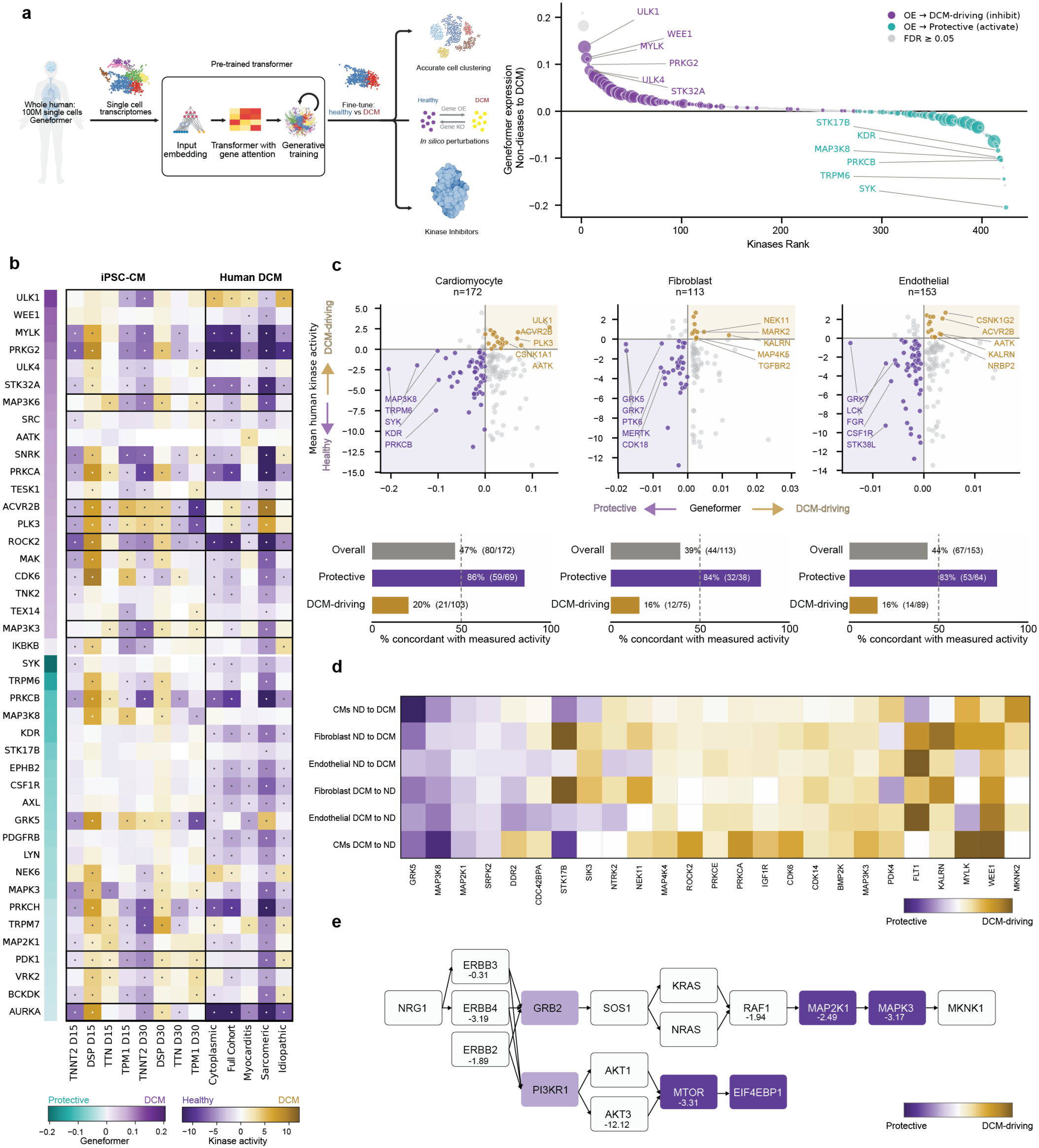
Geneformer-guided prioritisation of kinase targets in dilated cardiomyopathy, cross-validated against kinase activity inference. **a**, Schematic of the Geneformer perturbation workflow. **b**, Kinase activity heatmap for the top 20 pDCM-driving and top 20 protective Geneformer-nominated kinases (FDR < 0.05), across eight iPSC-CM mutation backgrounds (TNNT2, DSP, TTN, TPM1; day 15/30) and human cohort classifications (full cohort, non-sarcomeric, sarcomeric, myocarditis, and idiopathic). Gold: disease-enriched activity; purple: non-diseased-enriched. Dots mark p ≤ 0.05. **c**, Top, Geneformer shift score compared to mean human kinase activity for every kinase with a significant call, in cardiomyocytes (in-silico overexpression ND→DCM, n = 172), fibroblasts (deletion ND→DCM, n = 113) and endothelial cells (deletion ND→DCM, n = 153). Coloured points are concordant, meaning the direction Geneformer predicts matches the direction the measured activity moves; the five strongest concordant kinases on each side are labelled. Grey, discordant. **d**, 25 kinases reaching significance in all three cell types, across six perturbation runs, ordered from most protective to most disease-driving. Colour, Gold: disease-enriched activity; purple: non-diseased-enriched. **e**, Measured human kinase activity mapped onto the NRG1–ERBB cascade. Values are mean kinase activity in pDCM myocardium Shaded nodes are those Geneformer calls protective (purple, protective).

**Extended Data Fig. 10.**
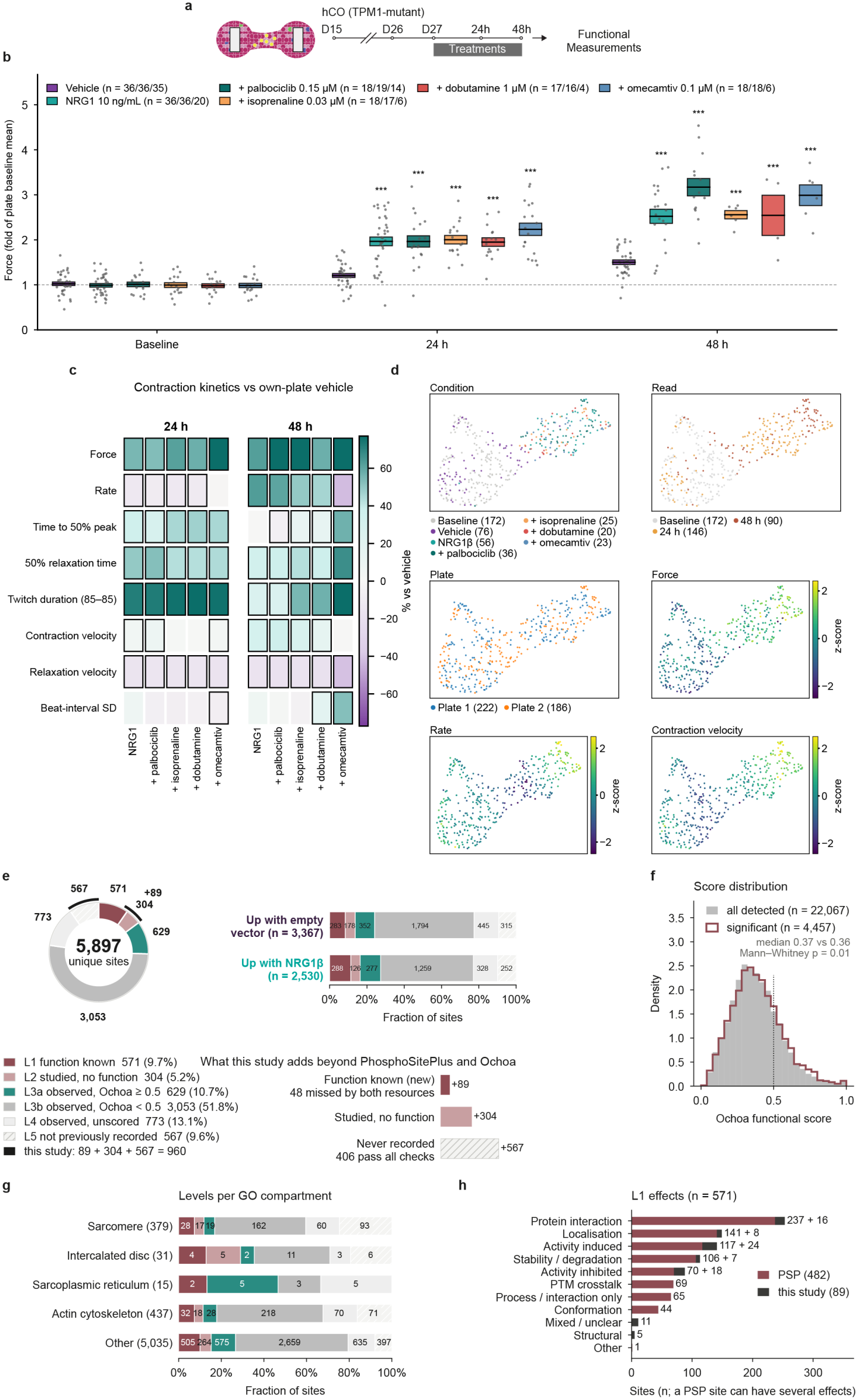
Functional annotation of NRG1β-regulated phosphosites in TPM1 pDCM monolayers, and recombinant human NRG1 (rhNRG1) increases contractile force in human cardiac organoids. a, Graphic experimental design. b, Force at baseline, 24 h and 48 h relative to the mean baseline force (dashed line) after rhNRG1 10 ng/mL alone or with palbociclib 0.15 µM, isoprenaline 0.03 µM, dobutamine 1 µM or omecamtiv mecarbil 0.1 µM, versus vehicle. n showed per group at baseline / 24 h / 48 h. Boxes, mean ± s.e.m.; centre line, mean; dots, individual organoids. ANCOVA on log2 force with log2 baseline force as covariate, each arm versus the vehicle of its own plate (NRG1 alone, tested on both plates, with plate as covariate), Benjamini–Hochberg correction within each timepoint: every NRG1 arm, +53% to +77% at 24 h and +58% to +93% at 48 h versus vehicle (q < 0.001). Outliers were removed by one rule applied to every group: within each plate, group and timepoint. c, Contraction kinetics at 24 h (left) and 48 h (right): Parameters: force, beating rate, time to 50% peak, 50% relaxation time, twitch duration (85–85%), normalised contraction and relaxation velocity (relaxation velocity as magnitude) and beat-interval s.d. Colour, % difference from vehicle (teal, higher; purple, lower); black outline, p < 0.05. d, UMAP of all organoid reads (baseline, 24 h and 48 h; 408 reads), built from 4 features from Tempo.ai contraction parameters, coloured accordingly (n shown; baseline reads are before treatment). e, Levels of the 5,897 unique sites significant at one or more timepoints (left). Levels by direction, taken from each site’s most significant timepoint: up with empty vector (n = 3,367; purple) and up with NRG1β (n = 2,530; teal; centre). Sites added beyond PhosphoSitePlus and Ochoa (bottom).. f, Ochoa score of significant sites with a score (n = 4,457; outline) and of all detected sites with a score (n = 22,067; grey); medians 0.37 and 0.36; Mann–Whitney P = 0.01. Dotted line, 0.5. g, GO cellular compartment: sarcomere (n = 379), intercalated disc (31), sarcoplasmic reticulum (15), actin cytoskeleton (437) and other (5,035). h, Regulatory effects of the 571 L1 sites: PhosphoSitePlus annotations and effects of the 89 sites added by literature curation (dark). *p < 0.05; **p < 0.01; ***p < 0.001.

**Supplementary Fig. 1.**
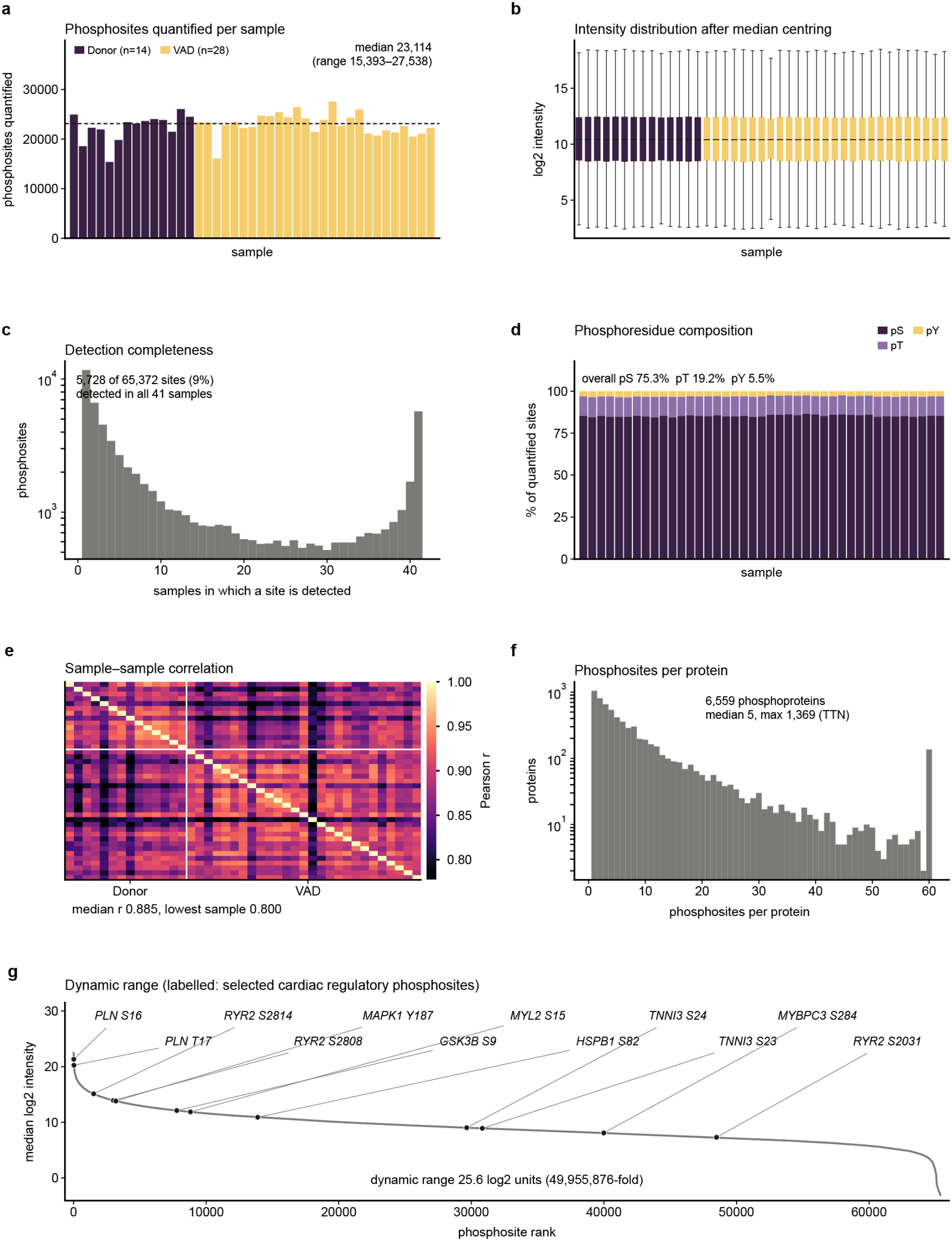
Quality control of the human myocardial phosphoproteome. **a**, Phosphosites quantified per sample; dashed line, median (22,819; range 7,131–27,538). **b**, Distribution of log2 intensities per sample after median centring (DCM 4 outlined). Boxes, interquartile range; centre line, median; whiskers, 1.5 × interquartile range; dashed line, overall median. **c**, Detection completeness: number of phosphosites (log scale) by the number of samples in which each is detected, **d**, Phosphoresidue composition: percentage of quantified sites on serine (pS), threonine (pT) and tyrosine (pY) in each sample; overall pS 76.1%, pT 18.4%, pY 5.4%. **e**, Pearson correlation between samples, computed on complete case phosphosites (n = 3,109). Samples are grouped by donor and pDCM (white lines). Median r = 0.910; the dark row and column is DCM 4 (excluded; median r = 0.496). **f**, Number of phosphosites per protein (log scale; values above 60 are shown in the last bin): 6,515 phosphoproteins, median 5 sites, maximum 1,281 (TTN). **g**, Dynamic range: median log2 intensity of each phosphosite, ranked from most to least abundant, spanning 25.5 log2 units (4.9 × 10^7^-fold). Labelled: selected cardiac regulatory phosphosites (PLN S16 and T17; RYR2 S2808, S2814 and S2031; MYL2 S15; TNNI3 S23 and S24; MYBPC3 S284; HSPB1 S82; MAPK1 Y187; GSK3B S9).

**Supplementary Fig. 2.**
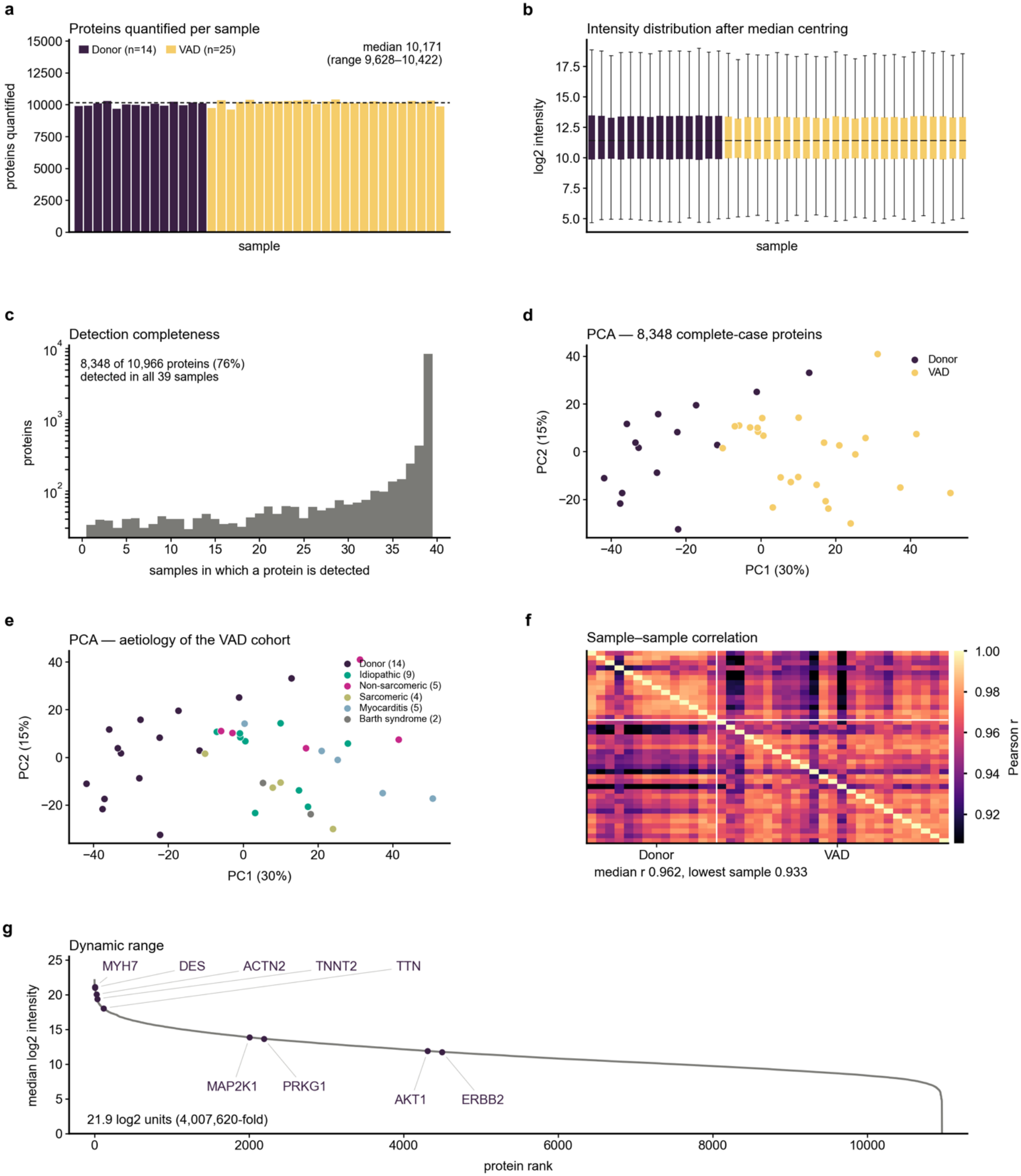
Quality control of the human myocardial proteome. **a**, Proteins quantified per sample; dashed line, median (10,171; range 9628–10,422). **b**, Distribution of log2 intensities per sample. Boxes, interquartile range; centre line, median; whiskers, 1.5 × interquartile range; outliers; dashed line, overall median. **c**, Detection completeness: number of proteins (log scale) by the number of samples in which each is detected; 8,348 of 10,966 proteins (76%) are detected in all 39 samples. **d**, PCA of the 8,348 complete-case proteins, coloured by group (PC1, 30% of variance; PC2, 15%). **e**, The same PCA coloured by aetiology (Table 1): idiopathic (n = 9), non-sarcomeric (n = 5), sarcomeric (n = 4) and myocarditis (n = 5). **f**, Pearson correlation between samples, computed on complete-case proteins; the colour scale runs from the 2^nd^ percentile of r to 1. Samples are grouped by donor and pDCM (white lines). Median r = 0.962. **g**, Dynamic range: median log2 intensity of each protein, ranked from most to least abundant, spanning 21.9 log_2_ units (4.0 × 10^6^-fold). Labelled: sarcomeric and cytoskeletal proteins (MYH7, DES, ACTN2, TNNT2, TTN) and signalling kinases analysed in this study (MAP2K1, PRKG1, AKT1, ERBB2).DCM 4 and DCM 19 samples excluded as technical outliers.

**Supplementary Fig. 3.**
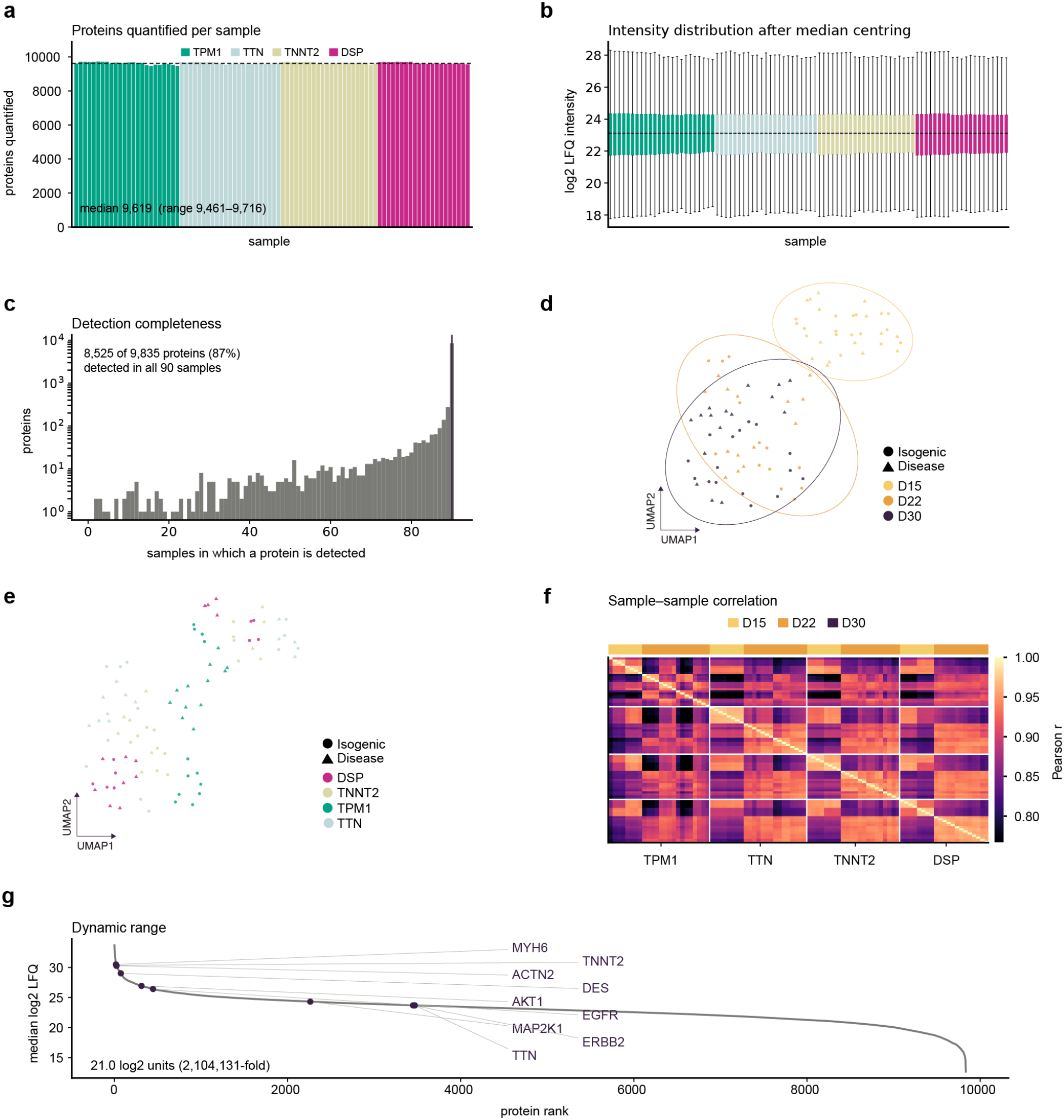
Quality control of the iPSC-cardiomyocyte proteome. a, Proteins quantified per sample, coloured by genotype; dashed line, median (9,619; range 9,461–9,716). b, Log_2_ intensity distributions after median centring. Boxes, interquartile range and median; whiskers, 1.5 × IQR. c, Number of samples in which each protein was quantified., of 9,835 proteins, 8,525 (87%) were detected in all 90; overall missingness 2.1%. Log-scaled y axis. d, PCA coloured by timepoint, shaped by condition. e, The same components coloured by genotype. f, Pearson correlation between all sample pairs, ordered by genotype; colour strip, timepoint. Median r = 0.961 within replicate groups and 0.888 overall, and every sample’s nearest neighbour lies within its own genotype. g, Dynamic range: median log_2_ intensity against abundance rank, with selected sarcomeric and signalling proteins indicated.

**Supplementary Fig. 4.**
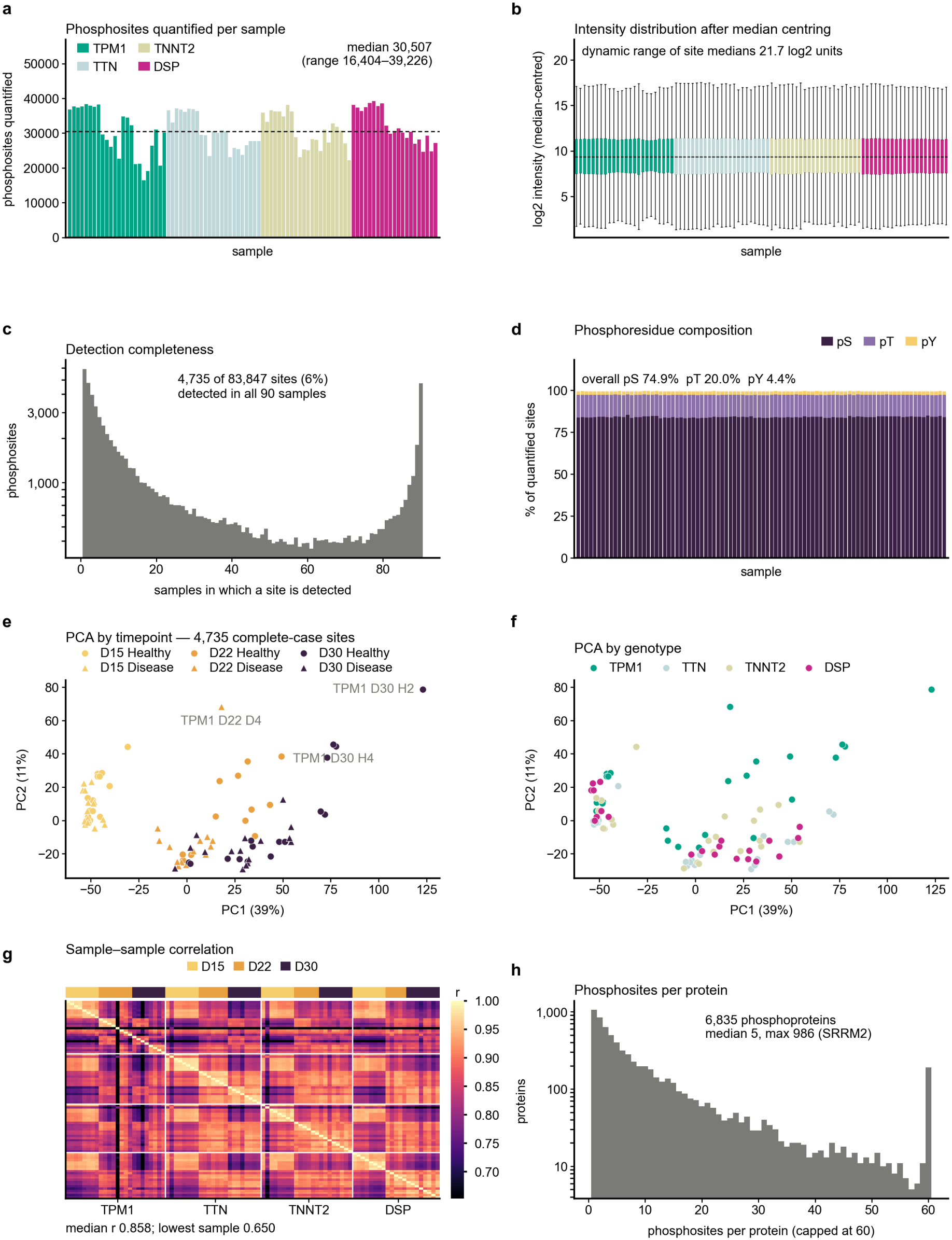
Quality control of the iPSC-cardiac phosphoproteome. **a**, Phosphosites quantified per sample, coloured by genotype; dashed line, median (25,783; range 14,304–29,916). **b**, Distribution of log2 intensities per sample after median centring. Boxes, interquartile range; centre line, median; whiskers, 1.5 × interquartile range; outliers not shown; dashed line, overall median. **c**, Detection completeness: number of phosphosites (log scale) by the number of samples in which each is detected; 4,733 of 34,423 sites (14%) are detected in all 90 samples. **d**, Phosphoresidue composition per sample; overall pS 85.5%, pT 12.1%, pY 1.7%. **e**, PCA of the 4,733 complete-case sites, coloured by timepoint (circles, control; triangles, disease); PC1, 33% of variance; PC2, 12%. The three samples furthest from their timepoint and condition group are labelled (H, control; D, disease; number, replicate). **f**, The same PCA coloured by genotype. **g**, Pearson correlation between samples, computed on complete-case sites; the colour scale runs from the 2nd percentile of r to 1. Samples are grouped by genotype (white lines) and ordered by timepoint (top bar) and condition. Median r = 0.859; lowest sample, TPM1 disease day 22 replicate 4 (r = 0.650). **h**, Number of phosphosites per protein (log scale; values above 60 are shown in the last bin): 5,356 phosphoproteins, median 3 sites, maximum 721 (SRRM2).

**Supplementary Fig. 5.**
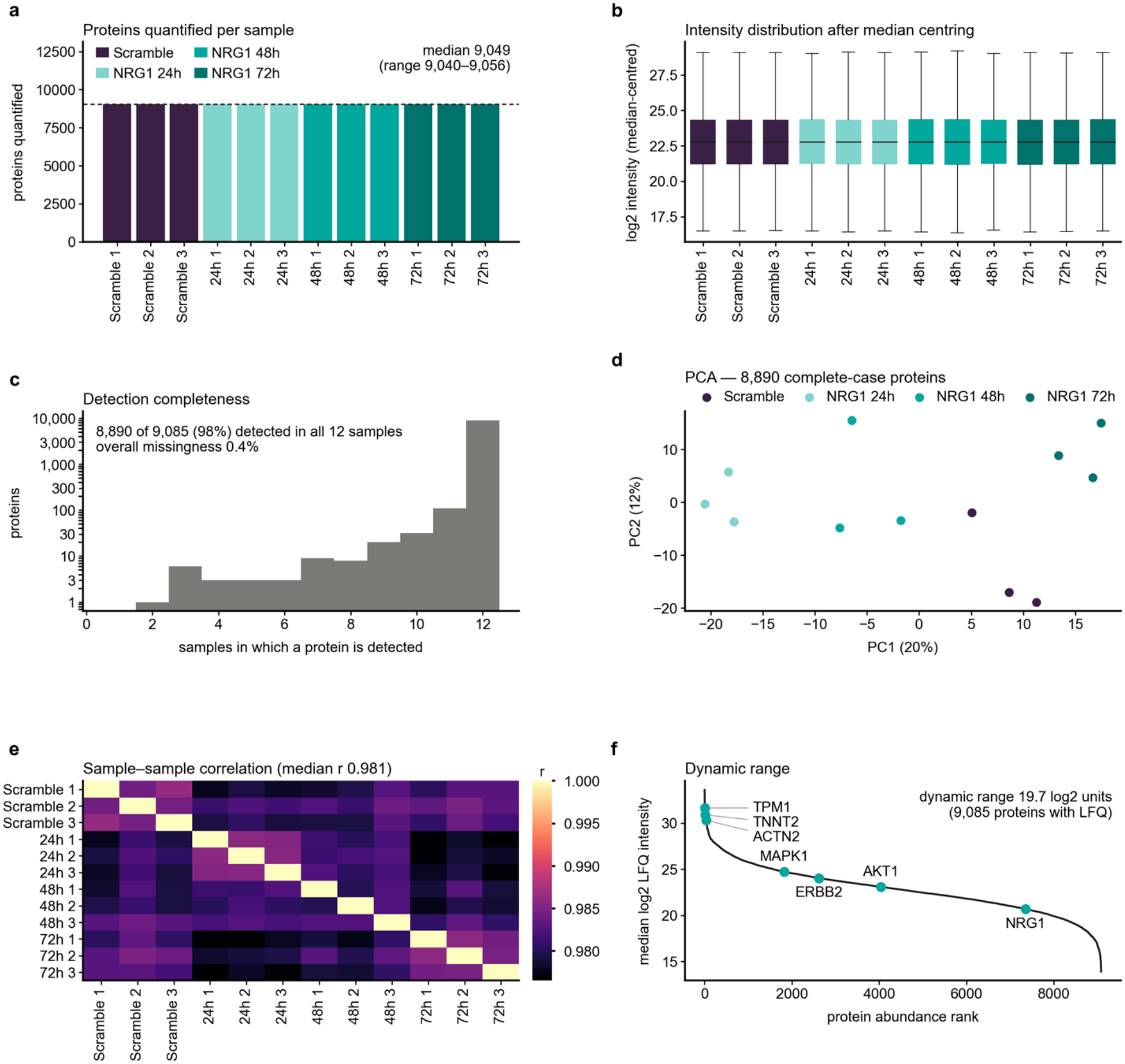
Quality control of the NRG1β time-course proteome. a, TPM1 pDCM iPSC monolayers, AAV6-empty vector (Scramble) and AAV6-NRG1β at 24, 48 and 72 h (n = 3 each). Proteins quantified per sample (median 9,049; range 9,040–9,056). b, Intensity distributions after median centring. c, Number of samples in which each protein is detected; 8,890 of 9,084 proteins (98%) in all 12 samples. d, PCA of complete-case proteins. e, Sample–sample Pearson correlation (median r = 0.981). **f**, Dynamic range: median log2 LFQ intensity against abundance rank, with selected sarcomeric and signalling proteins marked.

**Supplementary Fig. 6.**
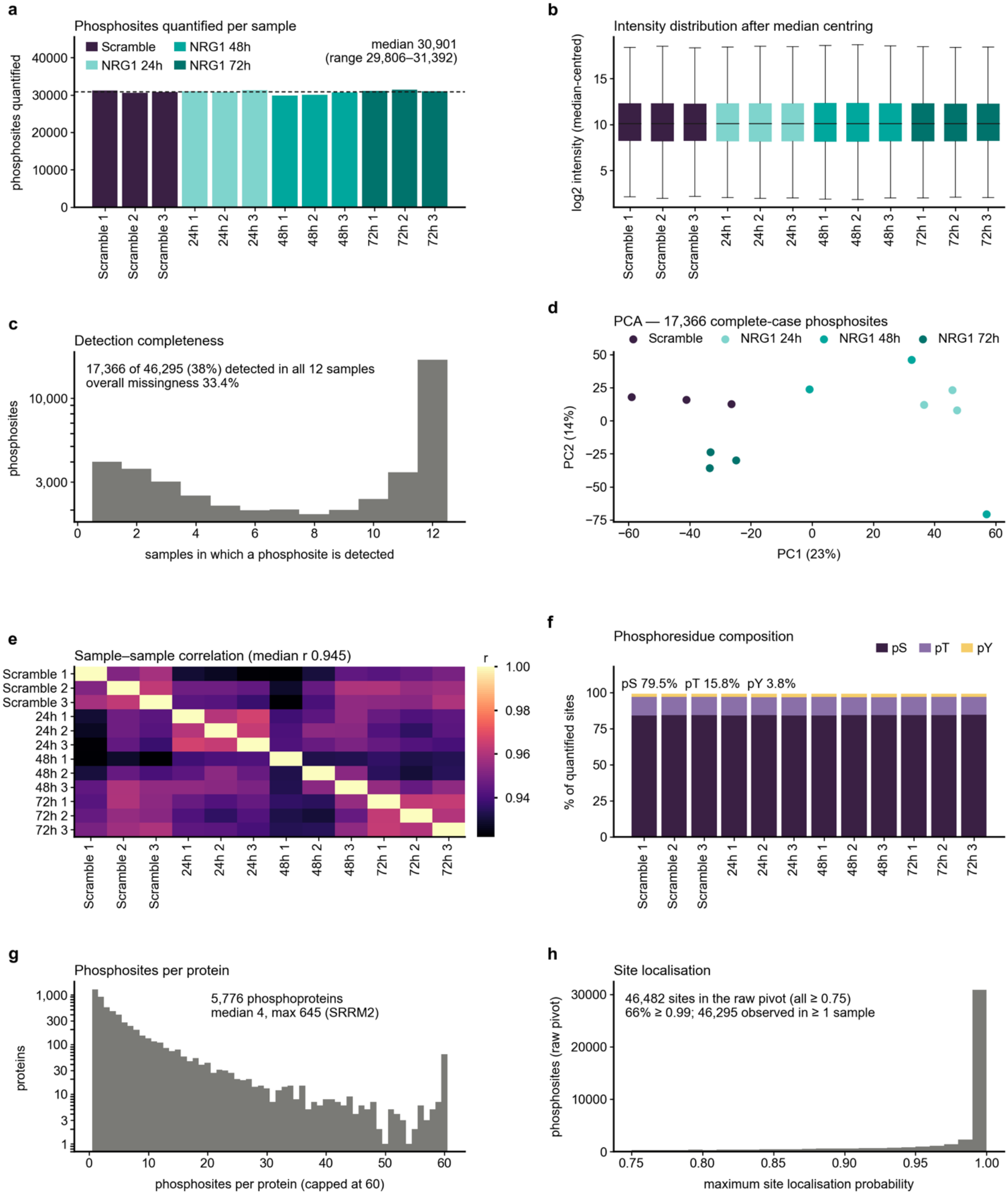
Quality control of the NRG1β time-course phosphoproteome. **a**, TPM1 pDCM iPSC monolayers, AAV6-empty vector (Scramble) and AAV6-NRG1β at 24, 48 and 72 h (n = 3 each). Phosphosites quantified per sample (median 29,935; range 28,832–30,396). **b**, Intensity distributions after median centring. **c**, Number of samples in which each site is detected; 17,357 of 38,637 sites (45%) in all 12 samples. **d**, PCA of complete-case sites. **e**, Sample–sample Pearson correlation (median r = 0.945). **f**, Phosphoresidue composition (pS 82.6%, pT 13.6%, pY 2.9%). **g**, Phosphosites per protein (5,613 phosphoproteins). **h**, Site localisation probability in the raw data (all ≥ 0.75; 66% ≥ 0.99).

